# Stop-codon readthrough by the trans-acting selenocysteine incorporation system (R-SECIS)

**DOI:** 10.64898/2026.12.28.777188

**Authors:** Denis Susorov, Isabelle Loop, Andrei A. Korostelev

## Abstract

Nonsense mutations lead to premature stop codons and account for a large fraction of human genetic disorders. A premature stop codon yields a truncated peptide, preventing the production of the full-length functional protein. Readthrough of premature stop codons to produce full-length proteins can be induced by small molecules, suppressor tRNAs, or release-factor degraders. However, these approaches lack specificity as they can affect authentic stop codons within many mRNAs. We show that a natural cellular system of incorporating a selenocysteine (Sec) amino acid can be employed *in trans* to specifically readthrough the disease-causing stop codons. Here, the sequence specificity of readthrough is achieved by base-pairing of a *r*eadthrough-inducing *<u>se</u>*leno*<u>c</u>*ysteine *i*nsertion *<u>s</u>*equence (R-SECIS) oligonucleotide to the nonsense mRNA of interest. We demonstrate that R-SECIS nucleic acids are efficient in cell extracts and cells, representing a novel, highly specific and modifiable platform to premature stop codon readthrough.

**Graphical abstract:** 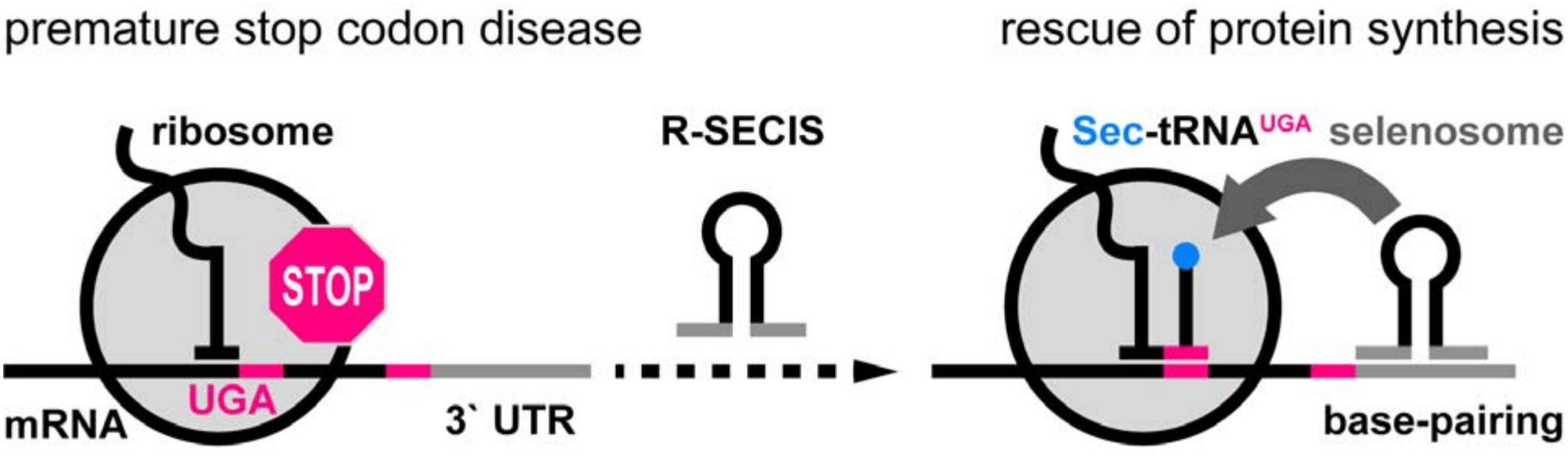

## Introduction

Nonsense mutations lead to premature stop codons accounting for >10% of human genetic disorders (1). Premature stop codons, also termed premature termination codons (PTC), lead to truncated, non-functional, or toxic proteins (Figure 1A, B) (1). Expression of the full-length protein requires PTC suppression, also termed “readthrough”, requiring the incorporation of an amino acid at the PTC followed by canonical translation until the authentic stop codon (Figure 1A). Current approaches to induce PTC readthrough—including aminoglycosides, suppressor tRNAs, and termination factor degraders—act on the translational machinery rather than targeting a specific disease-causing mRNA (2–5). Their application may therefore affect translation more generally by inducing readthrough on normal mRNAs (6). Targeted readthrough of disease-causing PTCs can be induced by antisense oligonucleotides (R-ASOs), but the nucleotide context immediately downstream of the PTC may limit the efficiency and thus the utility of R-ASOs on some disease-causing mRNAs (7). Thus sequence-specific yet generalizable treatments of PTC are required.

**Figure 1.**
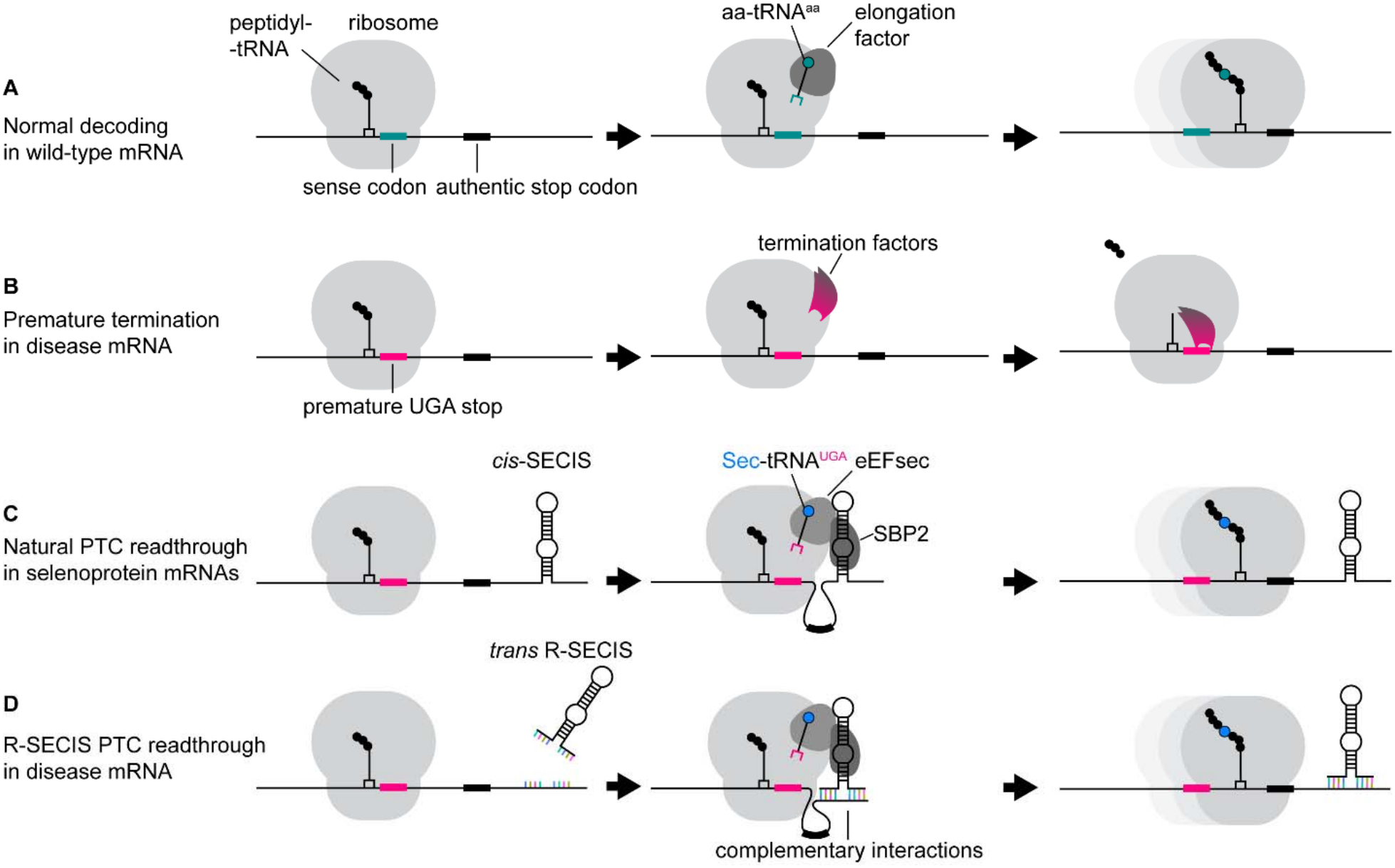
Suppression of premature UGA termination by selenocysteine incorporation. (**A**) Normal decoding of a codon by aa-tRNA. (**B**) Nonsense mutations lead to premature termination (stop) codons resulting in protein truncation. (**C**) Endogenous cellular selenocysteine incorporation system (SECIS) induces readthrough of UGA PTCs. (**D**) Harnessing the trans-acting SECIS to induce read-through on a disease-causing mRNA (R-SECIS).

In all branches of life, premature UGA codons can be recoded into selenocysteine (Sec), the 21^st^ proteinogenic amino acid, via a specific mRNA element known as a <u>se</u>leno<u>c</u>ysteine incorporation <u>s</u>equence (SECIS) (8, 9). Eukaryotic SECIS elements reside in 3′ untranslated regions (UTRs) and feature a stem-loop structure with an internal bulge; only a few conserved bulge nucleotides are critical for function (10). The SECIS stem-loop binds to SECIS-binding protein 2 (SBP2), which recruits the Sec-specific elongation factor (eEFSec) with Sec-tRNA^UGA^ to the UGA-bound ribosome (Figure 1C) (11–14).

Overexpression of an isolated SECIS element has been shown to promote some readthrough of a PTC in a reporter mRNA, but the SECIS element did not target a specific mRNA (8). Here, we show that exogenous SECIS RNAs can be directed to the target mRNA via base complementarity to induce efficient readthrough of premature UGA codons, which comprise ∼40% of pathological PTCs (Figure 1D) (1). These *r*eadthrough-inducing SECIS (R-SECIS) RNAs promote readthrough of PTCs in various sequence contexts, including “strong termination contexts” recalcitrant to other readthrough approaches. Delivered as a synthetic nucleic acid or as an expression construct, R-SECIS induces robust nonsense readthrough in various systems, including human cells, highlighting the therapeutic potential of this mRNA-specific strategy.

## Materials and methods

### Reporter mRNA and R-SECIS design

The reporter mRNAs were designed as described previously (7). Briefly, the constructs contained the rabbit beta-globin 5′ untranslated region (UTR) followed by a twin-strep tag, a premature stop codon of interest in the authentic amino acid and nucleotide context, nanoluciferase, and either the rabbit beta-globin 3′ UTR (wild type and modified) or human *CFTR* 3′ UTR. Sequences of human SECIS elements (SelX, SelP, and GPX4) were retrieved from SelenoDB (15) (http://selenodb.crg.eu/) and either introduced into the 3′ UTR of mRNA reporters or appended with sequences complementary to the target 3′ UTR. The designed SECIS-containing RNAs were checked for proper folding at the Selenoprotein prediction server (16) (https://seblastian.crg.es/). The DNA constructs were ordered from Genewiz (Azenta).

### Expression and purification of human SBP2

Human SBP2 construct was ordered from Genewiz (Azenta) and the fragment corresponding to amino acids 408-854 was cloned into pET-28a(+) vector as an N-terminus His-tag protein using HiFi DNA Assembly kit (NEB). SBP2 was overexpressed in BLR(DE3) (Novagen) *E. coli* induced with 1mM IPTG overnight at 22°C with shaking. Cells were pelleted by centrifugation at 4000 *g*, 4°C for 20 min, resuspended in lysis buffer (50 mM Tris-HCl, pH 7.5; 300 mM KCl; 15% glycerol; 0.1% Triton X-100; 6 mM beta-mercaptoethanol; cOmplete™ EDTA-free Protease Inhibitor Cocktail (Roche)) and disrupted with M-110P homogenizer (Microfluidics). The lysate was clarified by centrifugation at 20,000 *g*, 4°C for 20 min, and the supernatant was applied to HisTrap HP affinity column (Cytiva) using AKTA Explorer FPLC system (Cytiva/GE Healthcare). The column was washed with buffer containing 50 mM Tris-HCl (pH 7.5), 300 mM KCl, 50 mM imidazole, 6 mM beta-mercaptoethanol, and proteins were eluted with a linear gradient of imidazole (50–300 mM) in the same buffer, collecting 3-ml fractions. Fractions containing the eluted SBP2 protein (identified by SDS-PAGE) were combined, dialyzed against buffer containing 40 mM Hepes-KOH (pH 7.5), 100 mM KCl, 10% glycerol, 6 mM beta-mercaptoethanol, applied to HiTrap Heparin HP column (Cytiva), and proteins were eluted with a linear gradient of 100–500 mM KCl in the same buffer, collecting 3-ml fractions. Fractions containing the eluted SBP2 protein (identified by SDS-PAGE) were combined, concentrated to 1 ml using 10 kDa Amicon filters (Sigma-Aldrich), and applied to HiLoad 16/600 Superdex 75 pg size exclusion column (Cytiva) in buffer containing 40 mM Hepes-KOH, pH 7.5, 300 mM KCl, 5% glycerol, and 6 mM beta-mercaptoethanol, collecting 3-ml fractions. Fractions containing the purified target protein were combined, concentrated/buffer-exchanged with buffer containing 40mM Hepes-KOH, pH 7.5, 100 mM KCl, 10% glycerol, 6 mM beta-mercaptoethanol using 10 kDa Amicon filters (Sigma-Aldrich), aliquoted, flash-frozen in liquid nitrogen, and stored at –80°C. The identity of the protein was confirmed by western blotting with antibodies against SBP2 (#12798-1-AP, Proteintech) and mass spectrometry analysis at the Mass Spectrometry Facility at UMass Chan Medical School.

### In vitro transcription

#### mRNAs

Oligonucleotides were ordered from IDT or Genewiz (Azenta), and constructs for model mRNAs were ordered from Genewiz (Azenta). Templates for *in vitro* transcription were generated using PCR with a forward primer bearing the T7 promoter sequence (5′-tttttTAATACGACTCACTATA<u>G,</u> the promoter sequence is uppercase, the first nucleotide of the transcript is underscored) and a reverse primer bearing 30 T nucleotides (nt), to generate a 30-nt poly(A) tail in the final transcript. Products of 50 µl PCR reactions were purified using Monarch miniprep silica columns (NEB) and PCR purification buffer set from QIAGEN. DNA was eluted from columns with milliQ ultrapure deionized water and used in an 80 µl transcription reaction containing 1×TB (166 mM Hepes-KOH, pH 7.5, 41 mM MgOAc_2_, 2 mM spermidine, 40 mM DTT. 0.01% Triton X-100), 8 mM each rNTP, and 2.7 µM of homemade T7 RNA polymerase. Reactions were incubated at 37°C with shaking for 2.5 hours, before adding 3 units of DNAse I (NEB) and DNAse I buffer (NEB) (to 1×) and incubating for 30 min. After DNAse I treatment, inorganic pyrophosphate was precipitated by centrifugation (17500 *g*, RT, 5 min), and supernatants were transferred to fresh tubes. mRNA products were precipitated with LiCl (2.5 M final) at –80°C for at least 1 hour, pelleted by centrifugation (21,000 *g*, 4°C, 10 min), washed with cold 80% ethanol, and dissolved in milliQ ultrapure water. mRNA concentration was determined by NanoDrop (Thermo Scientific) and the quality assessed by electrophoresis in 1% agarose/TBE gels.

For *in vitro* translation in HEK293 lysate, mRNAs were capped with Faustovirus Capping Enzyme (NEB), further polyadenylated with *E. coli* Poly(A) Polymerase (NEB, according to the manufacturer’s protocols), and precipitated with LiCl, as described above.

#### R-SECIS

R-SECIS RNAs were prepared by *in vitro* transcription, similarly to mRNAs, and long RNA contaminants were precipitated with 2.5 M LiCl. The supernatants were precipitated with 300 mM NaOAc and 2.5 volumes ethanol for at least 1 hour at –80°C, followed by centrifugation at 21,000 *g*, 4°C for 10 min. The pellets were resuspended in milliQ ultrapure water and applied to 10 kDA Amicon columns (Sigma-Aldrich) and filtered by centrifugation at 14,000 *g* for 5 min to remove free nucleotides and nucleotide fragments. The concentrates were washed four more times with milliQ ultrapure water and retrieved in a separate tube. R-SECIS concentration was estimated by NanoDrop (Thermo Scientific) and quality was assessed by electrophoresis in 1% agarose/TBE gels.

### mRNA:R-SECIS complex formation

Reporter mRNAs (final 3 µM) and R-SECIS (final 6 µM; 0, 1.5, 3, 6 µM for the titration experiment) were mixed separately or together with annealing buffer (final 50mM Tris-HCl, 50 mM KOAc) and annealed in a thermocycler (C1000 Touch, BioRad) for 5 min at 85°C, followed by slow cooling (0.1°C/sec) to 4°C. The complexes were diluted 10-fold in annealing buffer (to 0.3 µM) and added to *in vitro* translation reaction (to 30 nM).

### Modified R-SECIS

To introduce modifications in the full-length R-SECIS and due to the length limitations for commercial synthesis of modified RNAs, two halves of R-SECIS hairpin were ordered separately from IDT having five 2′ LNA modifications in the terminal nucleotides of both legs as well as 5′-phosphate in the 3′-half (5′-half: +C+C+T+T+TrArUrUrArGrCrCrArGrArArGrUrCrArGrArUrCrCrUrGrGrUrCrArCrUrGrCrArUrGrArUrCrCrGrCrUrCrUrGrGrUrCrArArArCrCrCrUrUrC; 3′-half: /5Phos/rCrArGrGrCrCrArGrCrCrArGrArGrUrGrGrGrGrArUrGrGrUrCrUrGrUrGrArCrCrUrGrCrGrCrUrCrArArGrGrGrGrCrUrUrCrArUrG+A+T+G+T+C, where rN are ribo- and +N are 2′LNA nucleotides). The halves were annealed in 5 mM Hepes-KOH (pH 7.5), 15 mM NaCl, and 0.1 mM EDTA, using a thermocylcer and setting described for mRNA:R-SECIS complex formation. The halves were then ligated by adding T4 RNA ligase (NEB), ATP (to 1mM), and T4 RNA ligase reaction buffer (NEB) incubating at room temperature for 4 hours. The reaction was stopped by addition of 1.5 volumes of denaturing sample buffer (1X TBE, 80% formamide, 50 mM EDTA, 0.025% bromophenol blue) and fractionated on a denaturing 8 M Urea/8% polyacrylamide (19:1 acrylamide/bis-acrylamide) in 1X TBE (24 W constant). Ligation products were visualized by UV shadow and extracted from gel fragments by crushing and soaking. RNAs were then concentrated and buffer exchanged with milliQ ultrapure water using 10 kDa Amicon filters (Sigma-Aldrich) and concentration was measured by NanoDrop (Thermo Scientific).

Chemically modified R-SECIS oligonucleotides were ordered from Synbio Technologies. To create click-chemistry linked incomplete R-SECIS, the azide and DBCO-containing halves (5′-rCrArGrGrCrCrArGrCrCrArGrArGrUrGrGrGrGrArU rGrGrUrCrUrG/iAzideN/rGrCrUrCrArArGrGrGrGrCrUrUrCrArUrGrArUrGrUrC-3′; /5DBCON/rCrUrGrCrArUrGrArUrCrCrGrCrUrCrUrGrGrUrCrArArArCrCrCrUrUrC-3′) were ordered from IDT. The nucleic acids were mixed in T4 RNA ligase buffer (NEB) and incubated for 3 hours at 25°C in a thermocycler, then ligated and purified as described above.

### In vitro translation

#### RRL

Reaction mixtures containing 50% rabbit reticulocyte lysate (RRL, nuclease-treated; Promega), 30 mM Hepes–KOH (pH 7.5), 50 mM KOAc, 1.0 mM Mg(OAc)_2_, 0.2 mM ATP, 0.2 mM GTP, 0.04 mM of each amino acid (Promega), 2 mM DTT were aliquoted into 75 µl portions and stored at –80°C. To freshly thawed aliquots, furimazine nanoluciferase substrate (Promega) was added (to 1% final), and the mixtures were aliquoted into 384-well plate (Corning Low Volume White Round Bottom), 9 μl per well. SBP2^408-854^ (to 100 nM final) or control dialysis buffer was added to the aliquots. For separate annealing experiments, R-SECIS (to 60 nM final) or milliQ ultrapure water was also added. The mixtures were incubated for 5 min at 30°C in a microplate reader (Tecan Spark). Translation reactions were initiated by adding mRNA (30 nM final) or mRNA:R-SECIS annealed complexes (30 nM final) and luminescence signal was recorded for 20 min in kinetic mode. Maximal changes of RLU per second were derived from the data and used as a measure of translation activity. The “mRNA only” samples were used as a baseline measure to obtain the fold change data. Experiments were performed in triplicate from separately prepared annealing mixtures using different batches of components (such as mRNA or R-SECIS) and run in different batches of lysates on different days.

#### HEK293T[GADD34-K3L] Stable Cell Line Generation

HEK293T cells were obtained courtesy of Wen Xue at UMass Chan Medical School and authenticated using ATCC STR Profiling. Cells were cultured at 37°C, 5% CO_2_ in sterile-filtered DMEM (Gibco) containing 10% tetracycline-free FBS (Gibco), 2 mM GlutaMAX supplement (Gibco), and 100 U/ml penicillin-streptomycin (Thermo Fisher). HEK293T cells stably integrated with a Tetracycline-regulated GADD34Δ1-240–P2A–K3L transgene were generated by sleeping beauty transposon insertion, essentially as described (17, 18). On day one, cells seeded in a 15-cm dish (CELLTREAT) were grown to 70–90% confluence the following day. On day two, cells were co-transfected with 500 ng of the Sleeping Beauty vector pSBtet-Hygro-GADD34_Δ1-240/P2A/K3L (Addgene #196136) and 50 ng of the expression vector encoding Sleeping Beauty transposase SB100X fused to SP1 (Addgene #154887) using Lipofectamine 3000, according to the manufacturer’s instructions. On day three, fresh media containing 300 µg/ml hygromycin B (Sigma-Aldrich) was added to select for cells with GADD34-K3L insertions. Hygromycin-resistant cells were selected for one week, then cells were trypsinized. and HEK293T[GADD34-K3L] cells were transferred for growth in T75 flasks (CELLTREAT). Prior to cryopreservation, cell cultures were confirmed to be mycoplasma-free using the MycoAlert Mycoplasma Detection Kit (Lonza), and integration and doxycycline-induced expression of the truncated GADD34 was confirmed by western blotting using an anti-GADD34 antibody targeting the C-terminus of GADD34 (Santa Cruz Biotechnology, #sc-373815).

#### Expi293[GADD34-K3L] Stable Cell Line Generation

Expi293 cells were purchased from Thermo Fisher and cultured in BalanCD HEK293 medium (Fujifilm Biosciences) supplemented with 4mM Glutamax (Gibco) or in Expi293 Expression Medium (Gibco). Cells were incubated at 37°C, 8% CO2 with shaking. Expi293 cells stably expressing GADD34Δ1-240 and K3L were generated as described above and in (18) with minor modifications. Cells were transfected using the ExpiFectamine 293 Reagent (Gibco). One day prior to transfection, cells were seeded to a density of 2.5–3.0 × 10^6^ cells/ml. On the day of transfection, 75-million cells were transferred to 25-ml fresh Expi293 Expression Media (Gibco) in a 125 ml shaking flask (Corning). The pSBtet-Hygro-GADD34_Δ1-240/P2A/K3L (2500 ng) and Sleeping Beauty transposase (250 ng) were diluted in Opti MEM (Gibco) to a final volume of 1.5 ml and gently mixed, and 80 µl of ExpiFectamine 293 Reagent was diluted in Opti MEM to a final volume of 1.5ml and gently mixed. After 5 minutes at room temperature, the diluted ExpiFectamine 293 Reagent was added to the diluted plasmid DNA, gently mixed, and incubated for 15–20 minutes. This solution was then added to cells. After 48 hours, medium containing 300 µg/ml hygromycin B (Sigma-Aldrich) was added and cells were incubated for 2 weeks to select for cells with GADD34-K3L insertions. Integration and doxycycline-induced expression of the truncated GADD34 was confirmed by western blotting using an anti-GADD34 antibody targeting the C-terminus of GADD34 (Santa Cruz Biotechnology, #sc-373815).

#### HEK293T[GADD34-K3L] Lysate Collection

HEK293T[GADD34-K3L] cultures were expanded to twelve 15-cm dishes for lysate collection. One day before lysis, cells were treated with 1 µg/ml doxycycline hyclate (Sigma-Aldrich) to induce expression of GADD34-K3L, and equipment including cell scrapers (Corning), Monoinject 29G insulin syringes (Covidien), 50-ml tubes (Falcon), 1.5-ml tubes (Thermo Fisher), and P200 and P1000 pipette tips (USA Scientific) were pre-cooled at –20°C, in preparation for lysis (19). On the day of lysate preparation, hypotonic extraction buffer (25 mM HEPES-KOH, pH 7.5; 0.5 mM Mg(OAc)_2_; 10 mM KOAc; and 2 mM DTT) was prepared on ice, and a wash solution of DPBS (Gibco) supplemented with 25 mM D-glucose (Gibco) was prepared in a separate beaker. Cells were supplemented with 0.5× NEAA (Gibco) 30 minutes before lysis. The remaining steps were performed on ice in a designated 4°C cold room. First, cells were chilled on ice for five minutes. Then, the culture medium was poured off, and cells were washed twice with DPBS+25 mM D-glucose before being scraped into 50-ml tubes containing DPBS+25 mM D-glucose. Cells were pelleted by centrifugation for 5 min at 600 *g*, 4°C. Supernatant was removed and cells were suspended in 3–9 ml DPBS+25mM D-glucose and transferred to 1.5-ml tubes. Cells were again pelleted by centrifugation for 5 min at 600 *g*, 4°C. Supernatants were removed, one pellet volume of hypotonic extraction buffer was added, and cells were carefully suspended using a pipette tip with a wide opening. After 30 min on ice, cells were lysed with 15–20 strokes through a sterile 29G insulin syringe. Cell debris was pelleted by centrifugation for 10 minutes at 21,000 *g*, 4°C. Of the resulting three phases, the middle phase was transferred into a clean 1.5-ml tube on ice. The lysates were again fractionated by centrifugation for 10 minutes at 21,000 *g*, 4°C, and the remaining middle phase was collected. The A260 absorbance was measured by NanoDrop (Thermo Scientific), and lysates were flash-frozen in liquid nitrogen and stored at –80°C.

#### Expi293[GADD34-K3L] Lysate Collection

Expi293[GADD34-K3L] cells were prepared as above with minor modifications. In 250-ml shaking flasks (CELLTREAT), cultures were seeded with 1.1×10^6^ cells/ml in 60 ml BalanCD media. On the following day, cultures were treated with 1 µg/ml doxycycline, and equipment including Monoinject 29G insulin syringes (Covidien), 50-ml tubes (Falcon), 1.5-ml tubes (Thermo Fisher), P200 and P1000 pipette tips (USA Scientific) were pre-cooled at –20°C. On the day of lysate preparation, hypotonic extraction buffer (30 mM HEPES-KOH, pH 7.6; 1 mM Mg(OAc)_2_; 10 mM KOAc; and 2 mM DTT) was prepared on ice, and a wash solution of DPBS+25 mM D-glucose (Gibco) was chilled on ice. Cells were supplemented with 0.5× NEAA (Gibco) 30 minutes before lysis. In addition, The remaining steps were performed on ice in a designated 4°C cold room. First, cells were collected into pre-chilled 50-ml Falcon tubes and centrifuged for 7 minutes at 600 *g*, 4°C. Supernatants were removed, and cells were washed with DPBS+25 mM glucose and centrifuged again for 7 minutes at 600 *g*, 4°C. Cells were suspended in a small volume of DPBS+25mM glucose, transferred to 1.5-ml tubes, and pelleted once more for 7 minutes at 600 *g*, 4°C. Supernatants were removed, one pellet volume of hypotonic extraction buffer was added, and cells were carefully suspended using a pipette tip with a wide opening. After 30 min on ice, cells were lysed with 15–20 strokes through a sterile 29G insulin syringe. Cell debris was pelleted by centrifugation for 10 minutes at 21,000 *g*, 4°C. Of the resulting three phases, the middle phase was transferred into a clean 1.5-ml tube on ice. The lysates were again fractionated by centrifugation for 10 minutes at 21,000 *g*, 4°C, and the remaining middle phase was collected. The A260 absorbance was measured by NanoDrop (Thermo Scientific), and lysates were flash-frozen in liquid nitrogen and stored at –80°C.

#### Translation-Ready HEK293T[GADD34-K3L] and Expi293[GADD34-K3L] Lysate Preparation

To prepare translation-ready lysates, crude lysate was diluted to 40 U A260 and supplemented with 20 mM HEPES-KOH (pH 7.4), 0.2 mM GTP, 1 mM ATP, 1 mM DTT, 8 mM creatine phosphate, 0.5 mM spermidine, 30 µM amino acids mix, 1.2 mM Mg(OAc)_2_ (0.75 mM for Expi293 lysate), 75 mM KOAc (50 mM for Expi293 lysate), 50 nM RNase inhibitor, and 4 mg/ml of creatine phosphokinase. Immediately before translation, lysates were thawed on ice and supplemented with 1% furimazine (Promega). The translation reactions in the lysate were performed as described for RRL.

### HEK293T Cell Maintenance and R-SECIS Transfections

HEK293T cells were grown and maintained at 37°C under 5% CO_2_ in complete DMEM (High Glucose, Gibco 11965092) supplemented with 10% FBS (Gibco A5670701). Cells were authenticated by ATCC STR profiling and routinely tested for mycoplasma using the Abcam Mycoplasma PCR detection kit (G238).

Transfections were performed as follows. On day one, a clear-bottom, white-walled 96-well tissue culture plate (Corning 3610) was pre-coated with 100 µl of a 10 µg/ml solution of polyethylenimine (PEI) to promote cell adhesion, as described (20). After a 10-minute incubation, the PEI solution was aspirated from the wells, and cultures were seeded in 100 µl of complete media so that wells reached 70–90% confluence the following day. If applicable, Na2SeO3 (Sigma-Aldrich 214485) was added at seeding to a final concentration of 100 nM. On day 2, cells were transfected using Lipofectamine 3000 (Invitrogen L3000008), according to the manufacturer’s instructions. In brief, Lipofectamine 3000 was diluted in Opti MEM (Gibco 31985062) in one tube, and P3000 Reagent and 100ng plasmid were diluted in Opti MEM in a second tube. Both tubes were agitated on a vortex mixer, and the samples collected to the bottom of each by a brief centrifugation before being combined and incubated for 10–15 min. Transfection complexes were then added to each well and incubated overnight at 37°C under 5% CO_2_. On day 3, cell viability was assessed using AlamarBlue HS reagent (Invitrogen A50100), according to the manufacturer’s instructions. Medium was removed from each well and replaced with phenol-red-free DMEM (Gibco 31-053-028) supplemented with 10% FBS (Gibco), 1X GlutaMAX (35050061), and 10% AlamarBlue HS reagent. After 2 hours at 37°C under 5% CO_2_, fluorescence was read at 560/590nm on a microplate reader (Tecan Spark). Finally, the nanoluciferase assay was performed. The medium containing AlamarBlue was removed from each well and replaced with 25 µl Opti MEM containing 1% furimazine substrate (Promega N1110). The addition of the furimazine substrate took place directly adjacent to the microplate reader so that readings could begin immediately. After 10 minutes on kinetic mode, the plate was removed from the microplate reader and cells were lysed in 30 µl of 2× RRL buffer (80 mM Tris–HCl, pH 6.8; 2% SDS; 20% glycerol; 10% β-mercaptoethanol; 8 M urea), covered with plate tape, and stored at –80°C until in-gel detection was performed.

Experiments were performed three times each with three technical replicates (wells), using separately recovered cells and separately prepared transfection mixtures on different days.

Nanoluciferase luminescence was not corrected for background since we observed crosstalk from the remote bright wells (such as expressing wild-type reporter). Given the inclusion of the background into the data, the results are expected to underestimate the effects, not to overestimate them. Luminescence was divided by background-corrected AlamarBlue fluorescence to normalize for cell numbers. The minimal signal obtained this way was used as a unit to compute the fold change data.

### Sec-dependent nanoluciferase BRET

In vitro translation mixtures were prepared as above and were allowed to run for 20 min at 30°C. An equal volume of selenocysteine enrichment buffer (final 50 mM MES; 50 mM NaH_2_PO_4_, pH 5.75; 100 mM NaCl; 4 mM MgCl_2_) was added to each reaction to reduce the pH and stop translation. Reactions were then supplemented with 100 µM 5-TMRIA (MedChem Express) and incubated in a thermocycler for 1 hour at 25°C. The mixtures were transferred into the wells of a 384-well plate (Corning Low Volume White Round Bottom), furimazine (1% final) was added at microplate reader (Tecan Spark), and luminescence was measured in scan mode. The scan maximum normalized and background-corrected signal at 623 nm was used to measure BRET. The experiments were performed four times from separately prepared annealing mixtures containing two different batches of mRNA and run in different batches of lysates on different days.

### Nano-Glo In-Gel Detection

Plates stored at –80°C were thawed at room temperature. Lysate from each well was resuspended and transferred to a 1.5-ml tube. Samples were heated at 95°C for 10 minutes, loaded onto a 4–20% SurePAGE gel (Genscript M00657), and fractionated at 140V for 1 hour. After electrophoresis, SDS-removal and nanoluciferase renaturation were performed as described (21). In brief, the gel was quickly rinsed three times with deionized water, then incubated three times for 20 minutes in SDS-removing buffer (50 mM Tris-HCl, pH 7.5; 1 mM DTT; 0.1 mM EDTA) on a shaker at room temperature. The gel was rinsed three times with deionized water between each wash. The washed gel was then placed in 50 ml renaturation buffer (50 mM Tris-HCl, pH 7.5; 5 mM DTT; 0.1 mM EDTA; 100 mM NaCl; 5 mM MgCl2; 0.04% Tween-20) and incubated at 4°C for 2 hours with gentle rocking. In-gel imaging was performed using the buffer and substrate provided in the Nano-Glo In-Gel Detection System (Promega N3020). To prepare the imaging solution, 10× buffer was diluted to 1× and then furimazine was diluted 1:500 in 1× imaging buffer. Before adding the solution to the gel, the ImageQuant Las4000 (GE Healthcare Life Sciences) was prepared. The method was set to chemiluminescence, the exposure type to incremental, the interval time to 3-minutes, and the sensitivity to high. Images were collected for up to 45 minutes (15 intervals). When the imager was ready, the gel was placed on a large, white weigh boat, the imaging solution was poured onto the gel, and the imaging was started. After completion, the method was changed to epi-illumination, the sensitivity to standard, the exposure type to precision, and the exposure time to 1/100 second to image the ladder. The gel was then rinsed three more times with deionized water and stained with Coomassie blue.

### Bioinformatics

R-SECIS secondary structure schemes were produced at Selenoprotein prediction server (16). R-SECIS alignments were performed in 4SALE (ver. 1.5) (22) using secondary structure restraints derived at Selenoprotein prediction server (16) and visualized in Jalview (ver. 2.11.4.1) (23).

To assess the distances between premature UGA and *cis*-SECIS elements, NCBI database (https://www.ncbi.nlm.nih.gov/) was searched for selenoproteins whose premature UGAs are close to the C-termini (9). The records corresponding to the mRNAs were retrieved and SECIS element positions were predicted using Selenoprotein prediction server (16). In parallel, the mRNA sequences were aligned in MACSE v2.07 (24) with the default settings, the alignments were visualized in Jalview (ver. 2.11.4.1) (23), and the positions of premature stops were extracted. The UGA-SECIS distances were calculated as differences between SECIS elements and premature UGAs positions.

To investigate SECIS*SBP2 interactions, selenosome*ribosome structure (14) (pdb: 7ZJW) and the corresponding cryo-EM data (emdb: EMD-14751) were opened in ChimeraX (25). To account for SBP2 residues modeled as Ala, AlphaFold (26, 27) model of human SBP2 (AF-Q96T21-3) was matched to the corresponding chain and flexibly fitted into the cryo-EM density using ISOLDE (28). To facilitate the visualization, a gaussian filter of sDev 1 was applied to the cryo-EM density and the density was colored in ChimeraX according to the underlying model chain or electrostatic potential.

To build Ramachandran plot for Sec residues, atomic models of Sec-containing proteins were downloaded from (29) (https://www.rcsb.org/), from which Sec phi/psi angles were extracted. The extracted angles were visualized over the general (no Gly, Pro, pre-Pro) amino-acids phi/psi density taken from the Top500 database (30), as distributed via the pyrama package (https://github.com/gerdos/PyRAMA).

### Data analysis and figures preparation

Data were analyzed in GraphPad Prism (versions 11.) and Microsoft Excel. The schemes of R-SECIS were visualized in Forna (31) using secondary structure constraints obtained at Selenoprotein prediction server (16) followed by editing in Adobe Illustrator. The figures were assembled in Adobe Illustrator.

## Results

### R-SECIS induces sequence-specific readthrough

We first developed the R-SECIS approach in the cell-free rabbit reticulocyte lysate (RRL) translation system. RRL is naturally devoid of SBP2 activity, thereby allowing us to specifically follow SECIS-driven UGA readthrough upon addition of recombinant SBP2 (Supplementary Figure 1A, B) (32).

To monitor readthrough, we targeted a reporter mRNA encoding a truncated retinal pigment epithelium (RPE65) coding region that terminates at a common disease-causing premature UGA mutation (at amino acid position 44 in *RPE65* mRNA) followed by an in-frame nanoluciferase and rabbit β-globin 3′ UTR (Figure 2A) (7).

**Figure 2.**
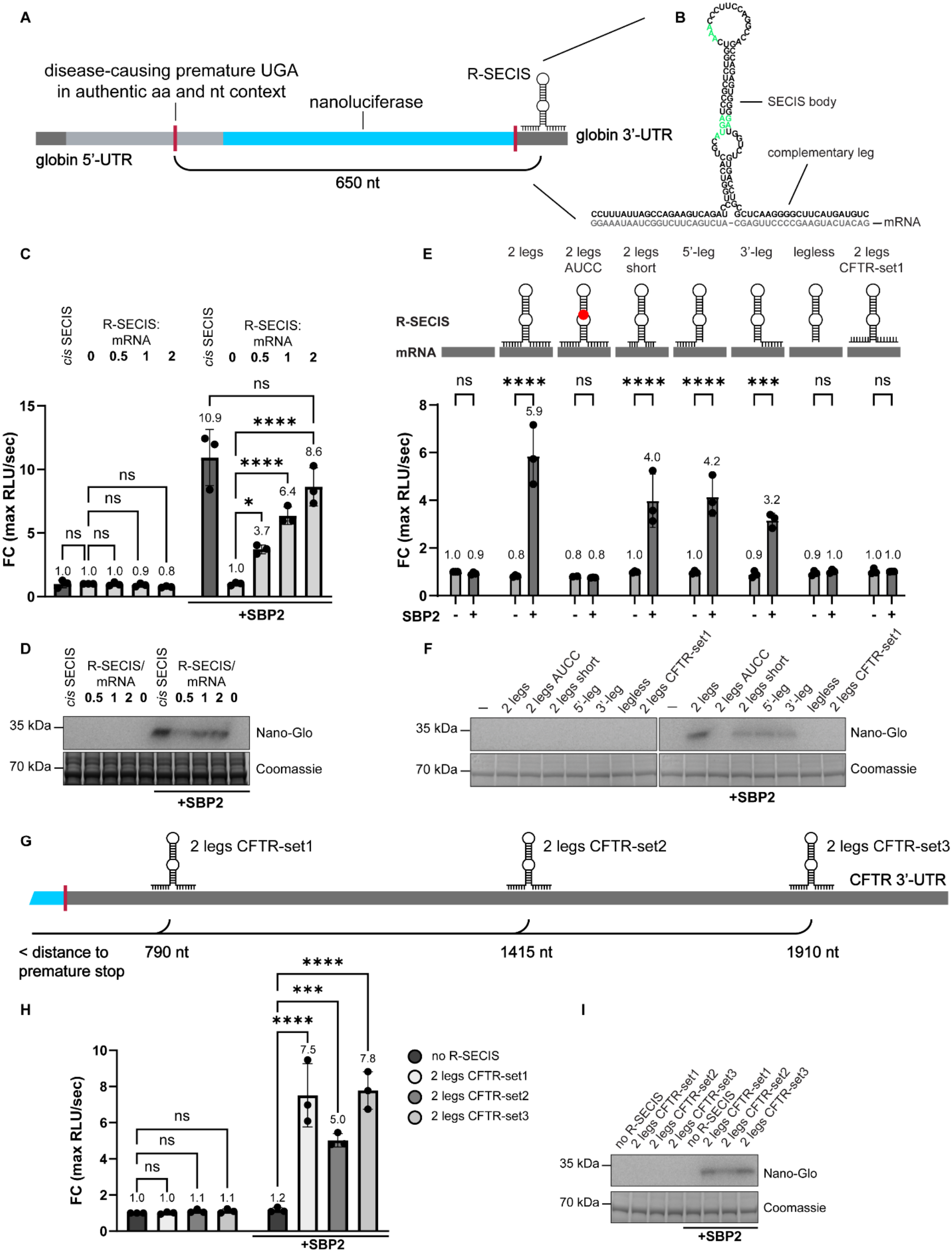
R-SECIS promotes sequence-specific readthrough of premature stop codons. (**A-B**) Schematic representations of (**A**) reporter mRNA with a short (92-nt) beta-globin 3′ UTR and (**B**) R-SECIS design. Nucleotides in green represent the conserved SECIS core. (**C**) Bar graph showing relative levels of nanoluciferase activity when increasing amounts of R-SECIS is pre-annealed to the 3′ UTR of a PTC-containing luciferase reporter (30 nM) and incubated in RRL in the presence or absence of 100 nM of recombinant SBP2.(**D**) In-gel luminescence analysis of samples from panel C, showing full-length nanoluciferase fusion protein (uncropped gels are shown in Supplementary Figure 2). (**E**) Schematic (upper) showing different R-SECIS configurations with two legs (long or short) complementary to the 3′ beta-globin UTR of the reporter; two complementary legs but mutated SBP2-binding bulge (AUCC); one complementary 5′ or 3′ leg; no complementary legs; or two non-complementary legs (*CFTR* sequence). The bar graph (lower) shows the relative (fold-change) translation rates (measured as max RLU/s) of the PTC-containing nanoluciferase reporter in RRL in the presence of the R-SECIS configurations shown above. The presence or absence of recombinant SBP2 is indicated below each bar. (**F**) In-gel luminescence analysis of samples from panel E, showing full-length nanoluciferase fusion protein (**G**) Schematic of the PTC-containing nanoluciferase reporter mRNA with a long (1557 nt) *CFTR* 3′ UTR (drawn to same scale as in panel A) and test positions of R-SECIS at the indicated distances from the PTC. (**H**) relative (fold-change) translation rates of the PTC-containing nanoluciferase reporter in RRL induced by R-SECIS targeting the 3′ UTR at the indicated distance from the PTC compared to the absence of R-SECIS. The presence or absence of recombinant SBP2 is indicated below the graph. (**I**) In-gel luminescence analysis of samples from panel H, showing full-length nanoluciferase protein. FC - Fold Change relative to the levels in the absence of R-SECIS. Data are presented as the mean and SD from 3 independent experiments. Statistical analysis was performed using a two-way ANOVA followed by Tukey’s multiple comparisons correction. P > 0.05 (ns), P ≤ 0.05 (*), P ≤ 0.01 (**), P ≤ 0.001 (***), P ≤ 0.0001 (****).

As a template R-SECIS, we chose SelX (also known as MSRB1 or SelR1) SECIS, one of the most active SECIS sequences (10). To the SelX SECIS stem-loop, we added 5′- or 3′-extensions (termed “legs”) that are expected to base pair to the 3′ UTR of the reporter mRNA and thereby induce readthrough (Figure 2B). Negative controls included R-SECIS constructs that lack base-pair complementarity. As a positive control, we generated a reporter with a *cis* SelX SECIS in the 3′ UTR. Testing different ratios of complementary R-SECIS to mRNA, we observed a concentration-dependent increase in readthrough, achieving ∼8-fold over background and matching the readthrough efficiency of the *cis* SECIS reporter (Figure 2C, D). Readthrough efficiency was reduced by shortening both legs from ∼20 to ∼10 nucleotides or by removing one leg (Figure 2E, F), consistent with reduced stabilities of the corresponding R-SECIS:mRNA duplexes. The “legless” or non-complementary R-SECIS controls failed to promote readthrough (Figure 2E, F). Notably, readthrough required the addition of SBP2 and was disrupted by mutations in the conserved SBP2-interacting bulge of R-SECIS (AUGA->AUCC; Figure 2E-F; Supplementary Figure 1C) (14), highlighting the involvement of the selenocysteine incorporation machinery. These results show that R-SECIS acts in a sequence-specific and SBP2-dependent manner and that the efficiency of readthrough depends on the strength of base pairing with the target mRNA.

*Cis* SECIS elements stimulate Sec-incorporation from virtually anywhere in the mRNA 3′ UTR (33). We therefore tested how the position of R-SECIS within the 3′ UTR affects readthrough. Using a reporter mRNA with a longer (1557 nt) human CFTR 3′ UTR (Figure 2G), we observed comparable readthrough via R-SECIS targeting this UTR at ∼500-700 nucleotides intervals (Figure 2H, I), suggesting a long-distance interaction through mRNA-looping. Such flexibility of R-SECIS toward the binding site would allow optimization of R-SECIS constructs with high specificities and accessibilities on a target mRNA.

We also compared the activity of R-SECIS to other known readthrough inducers, such as aminoglycoside G418, suppressor tRNA, and R-ASO, at weak or strong premature termination sites (3, 7, 34). A “weak” termination signal features a pyrimidine following a stop codon (e.g., UGAC), making it an inefficient termination site that is more prone to readthrough. A “strong” termination signal features a purine nucleotide after the stop codon (e.g., UGAA), which is challenging to read through. R-SECIS effectively promoted readthrough on either type of premature termination signal and often better than did other readthrough inducers (Supplementary Figure 3). R-SECIS therefore combines mRNA sequence-specificity with the high efficiency of readthrough in different termination contexts.

### R-SECIS placement near an authentic UGA stop codon

The above experiments employed reporter mRNAs with premature UGA and authentic UAA stop codons. In some PTC diseases, a UGA codon occurs at both the premature and authentic termination sites ((1) and (35)). Because some SECIS elements can suppress multiple UGA codons on an mRNA (36), we sought to reduce readthrough of the authentic UGA while maintaining readthrough of the premature UGA (Figure 3A). A minimum of ∼50 nt between a UGA codon and *cis* SECIS is required for efficient selenocysteine incorporation ((33) and Supplementary Figure 4A). This minimum spacing is consistent with the structure of the mammalian 80S selenosome (14), in which the SECIS element is bound at the head of the small ribosomal subunit, away from the mRNA entry channel and the UGA codon in the A site (Supplementary Figure 5A).

**Figure 3.**
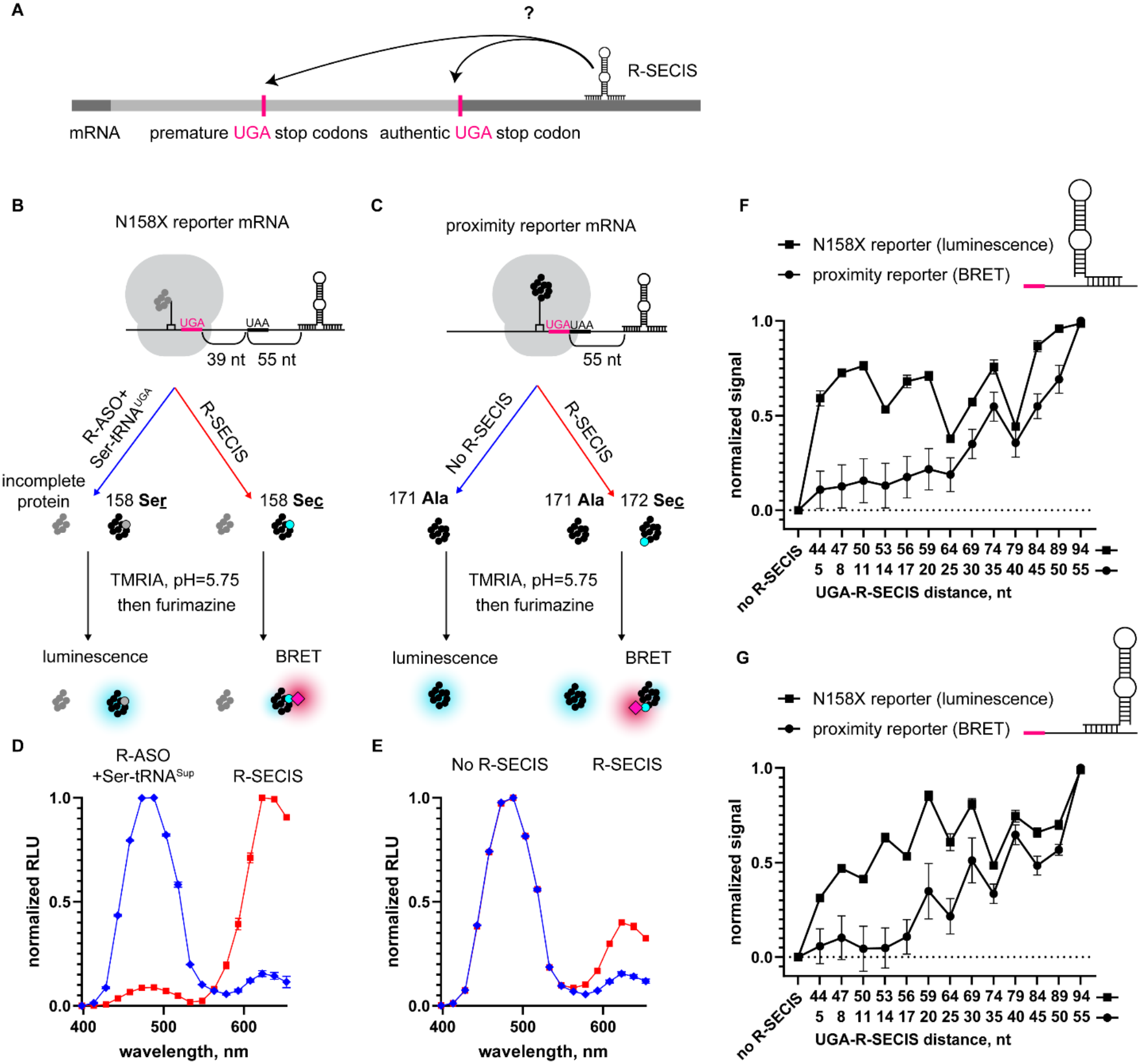
A minimal necessary distance between PTC and R-SECIS permits discrimination between premature and authentic UGA stop codons. (**A**) Schematics of an mRNA containing premature and authentic UGA stop codons potentially subject to R-SECIS readthrough. (**B**) Schematics of the N158X nanoluciferase reporter, its expression outcomes in the presence of R-ASO/Ser-tRNA^UGA^ or R-SECIS, and Sec-dependent labeling with fluorophore 5-TMRIA (magenta rhombus). (**C**) Schematics of the nanoluciferase proximity reporter, its expression outcomes with or without R-SECIS, and Sec-dependent labeling with fluorophore 5-TMRIA (magenta rhombus). (**D**) Normalized luminescence scans of the N158X reporter translated in RRL supplemented with SBP2, aligned with the outcomes in panel (B), show that Sec-dependent labeling results in BRET between nanoluciferase and TMR fluorophore. (**E**) Normalized luminescence scans of the proximity reporter translated in RRL supplemented with SBP2, aligned with the outcomes in panel (C), show that BRET between nanoluciferase and TMR allows us to track Sec incorporation. (**F, G**) Normalized Sec-incorporation efficiency as a function of PTC-to-R-SECIS distance monitored with N158X reporter luminescence (squares) and proximity reporter BRET (circles), for the 3′-legged (F) and 5′-legged (G) R-SECIS. Data are presented as the mean with SEM from 4 independent experiments (F, G) or mean and SD from two technical replicates (D, E).

We hypothesized that placing an R-SECIS close to the authentic UGA codon might prevent the undesired readthrough. To test this, we developed a bioluminescence resonance energy transfer (BRET) assay to measure selenocysteine incorporation. Here, selenocysteine-specific labeling (37, 38) with a fluorophore results in the energy transfer from nanoluciferase (∼460 nm) to the red fluorophore (∼620 nm) (39), thus reporting on selenocysteine presence (Figure 3D and Methods). We used two nanoluciferase reporter mRNAs: a “reference” reporter, in which the codon for asparagine 158 is replaced with UGA (N158X reporter) (Figure 3B); and a “proximity reporter” with UGA inserted immediately before the authentic UAA (Figure 3C). The CFTR 3′ UTR region downstream of the UAA codon was used for R-SECIS binding.

The N158X reporter luminescence entirely depends on readthrough (Figure 3B), since the incomplete 157-aa long nanoluciferase is inactive (40, 41). We expressed the N158X reporter in RRL in the presence of either suppressor Ser-tRNA^UGA^ and readthrough ASO (R-ASO) (7) or R-SECIS alone annealing ∼90 nt away from the stop codon, labeled nanoluciferase with tetramethylrhodamine-5-iodoacetamide (5-TMRIA) fluorophore, and recorded luminescence spectra (Figure 3D). The N158X reporter treated with R-ASO and suppressor tRNA produced only the nanoluciferase luminescence signal while the one treated with R-SECIS produced the red-shifted signal due to BRET, as expected (Figure 3D).

Having established the BRET assay, we turned to the proximity reporter. In contrast to N158X, the proximity reporter produces the complete 171-aa long nanoluciferase that in the presence of R-SECIS can be extended by one Sec residue at the C-terminus (Figure 3C). Both nanoluciferase species are expected to glow, but only the Sec extended form would display BRET. Thus, measuring BRET allows us to evaluate Sec incorporation efficiency in this reporter (Figure 3E).

To systematically analyze how distance between R-SECIS and the UGA codon affects readthrough efficiency, we generated R-SECIS constructs that anneal to the CFTR 3′ UTR at 5 to 55 nucleotides from the UAA stop codon (Figures 3F, G). We separately tested 5′- and 3′-legged variants, which might be differentially affected by ribosomal helicase activity near the stop codon (42). The N158X reporter luminescence served as a reference for R-SECIS activity unrestrained by distance due to the 39-nt linker (Figures 3B), and the proximity reporter BRET served as the distance-dependent output (Figure 3C). Comparison of these reporter outputs showed that Sec incorporation decreases as R-SECIS approaches the UGA codon, resembling the activity of *cis* SECIS elements (33). Specifically, at positions 5 to 20 nucleotides downstream of the authentic stop codon, R-SECIS strongly induced readthrough of the N158X reporter but not the proximity reporter (Figure 3F, G). A distance of ∼20 nt therefore appears to be a minimal distance for R-SECIS to induce efficient readthrough, and placing R-SECIS within 20 nt of an authentic stop codon may prevent its readthrough.

### Target complementarity can be incorporated into R-SECIS hairpin-loop

*Cis* SECIS elements have a highly conserved bulged stem-loop structure (Fig. 4A), consistent with its role bringing selenocysteine translation factors to the ribosome (10, 14). Indeed, we found that R-SECIS constructs derived from SelX, SelP, and GPX4 SECIS elements all efficiently promote SBP2-dependent readthrough (Figure 4A–B); their relative activities correlated with their reported *cis* SECIS activities (10).

**Figure 4.**
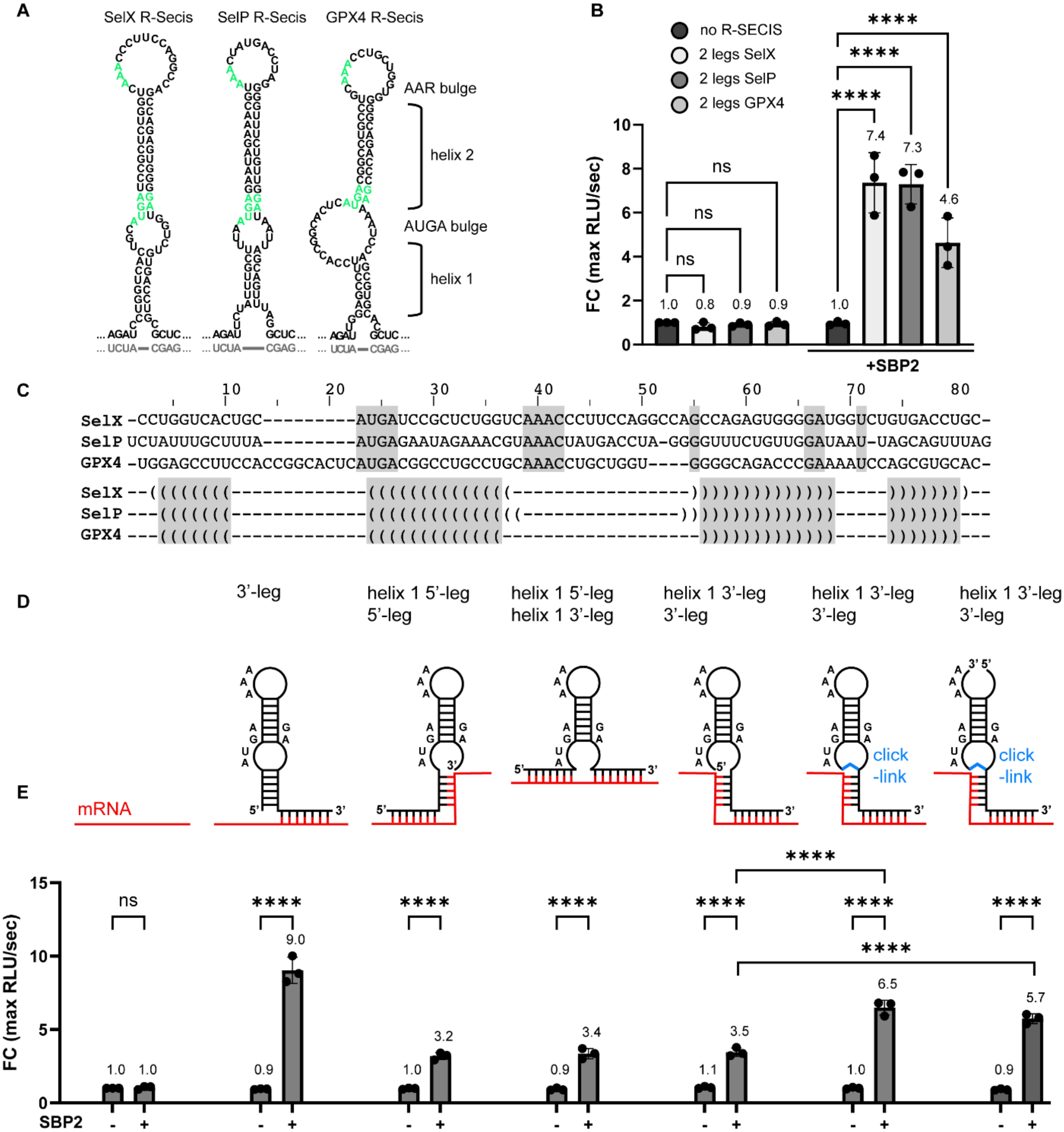
Canonical SECIS core in R-SECIS can be adjusted to bind an mRNA target. (**A**) Schematics showing R-SECIS derived from the SelX, SelP and GPX4 *cis* SECIS elements. (**B**) Relative translation rates of the PTC-containing reporter (Figure 2A) pre-annealed with SelX, SelP, and GPX4 R-SECIS in RRL in the presence or absence of recombinant SBP2. (**C**) Sequence and secondary structure alignments of the R-SECIS stem-loops. Conserved nucleotide sequences or secondary structures are highlighted in grey. (**D**) Schematics of R-SECIS constructs whose canonical secondary structures are partially replaced by mRNA-R-SECIS duplexes. (**E**) Relative translation rates of the PTC-containing reporter (Figure 2A) pre-annealed with the constructs from (D) and incubated in RRL in the presence or absence of recombinant SBP2. FC - Fold Change relative to the mRNA reporter control without R-SECIS. Data are presented as the mean and SD from 3 independent experiments. Statistical analysis was performed using a two-way ANOVA followed by Tukey’s multiple comparisons correction. P > 0.05 (ns), P ≤ 0.05 (*), P ≤ 0.01 (**), P ≤ 0.001 (***), P ≤ 0.0001 (****).

Aside from the conserved secondary structure and two conserved sequence motifs— the AUGA bulge (with a GA on the opposite strand) and the AAR trinucleotide (10)—the sequences of SECIS stem-loops are themselves divergent (Figure 4C). We therefore tested whether target base-pair complementarity could be integrated into the R-SECIS stem-loop to shorten them and make them more therapeutically relevant. We deleted the 5′- or 3′- or both halves of helix 1 of SelX R-SECIS and replaced one or the other or both with sequences complementary to mRNA, as indicated in Figure 4D. The shortened constructs retained partial readthrough activity compared to the complete R-SECIS (Figure 4E). The reduced activity might be due to suboptimal hybrid SECIS-mRNA structure near the disrupted AUGA motif (Figure 4E). Indeed the kink-turn conformation of the AUGA bulge (43) observed by cryo-EM (14) is thought to position the upper helix for functional interactions (Supplementary Figure 5A-D). Using a click-chemistry linker to tether the free 5′ end to the opposite strand (Supplementary Figure 5E-F) of the stem improved the activity of the shortened R-SECIS construct by 2-fold (Figure 4D–E), consistent with the crucial role of the AUGA bulge. The variant containing a click-link also tolerated a break at the top of the AAR loop (Figure 4E). These results indicate that R-SECIS can be modularized to produce shorter constructs, which may simplify production and nucleotide modification, promote escape from cellular dsRNA sensing (44) or processing machineries (45), and improve therapeutic development.

### Nucleotide modifications can improve R-SECIS activity

Chemical modifications improve the stability, efficiency, and specificity of nucleic acid therapeutics (46). To investigate how nucleotide modifications affect R-SECIS activity, we tested several modified variants of SelX-based R-SECIS in two experimental setups (Figure 5). In the first setup, R-SECIS and mRNA were annealed prior to the translation reaction (Figure 5A), so that a stable R-SECIS-mRNA complex exhibits efficient readthrough. In the second setup, mRNA and R-SECIS were added to the translation reaction separately to explore how non-specific affinity, potential nucleolytic cleavage, or other disruptive interactions might affect the readthrough efficiency. These reactions were performed in RRL or HEK293-derived Expi293F cell-free translation systems. Treated with micrococcal nuclease, RRL lacks intact endogenous mRNAs and many RNA-binding proteins and has low endogenous RNAse activity (47–50). Translation in RRL is cap- and poly(A)-tail-independent (Supplementary Figure 1D). By contrast, Expi293F lysates are not subjected to nuclease treatments and contain competing endogenous mRNAs, numerous RNA-binding proteins (51), and cytoplasmic nucleases (52, 53), and translation in Expi293F lysates is highly cap- and poly(A)-tail-dependent (Supplementary Figure 1D). We used capped and polyadenylated mRNA in all reactions.

**Figure 5.**
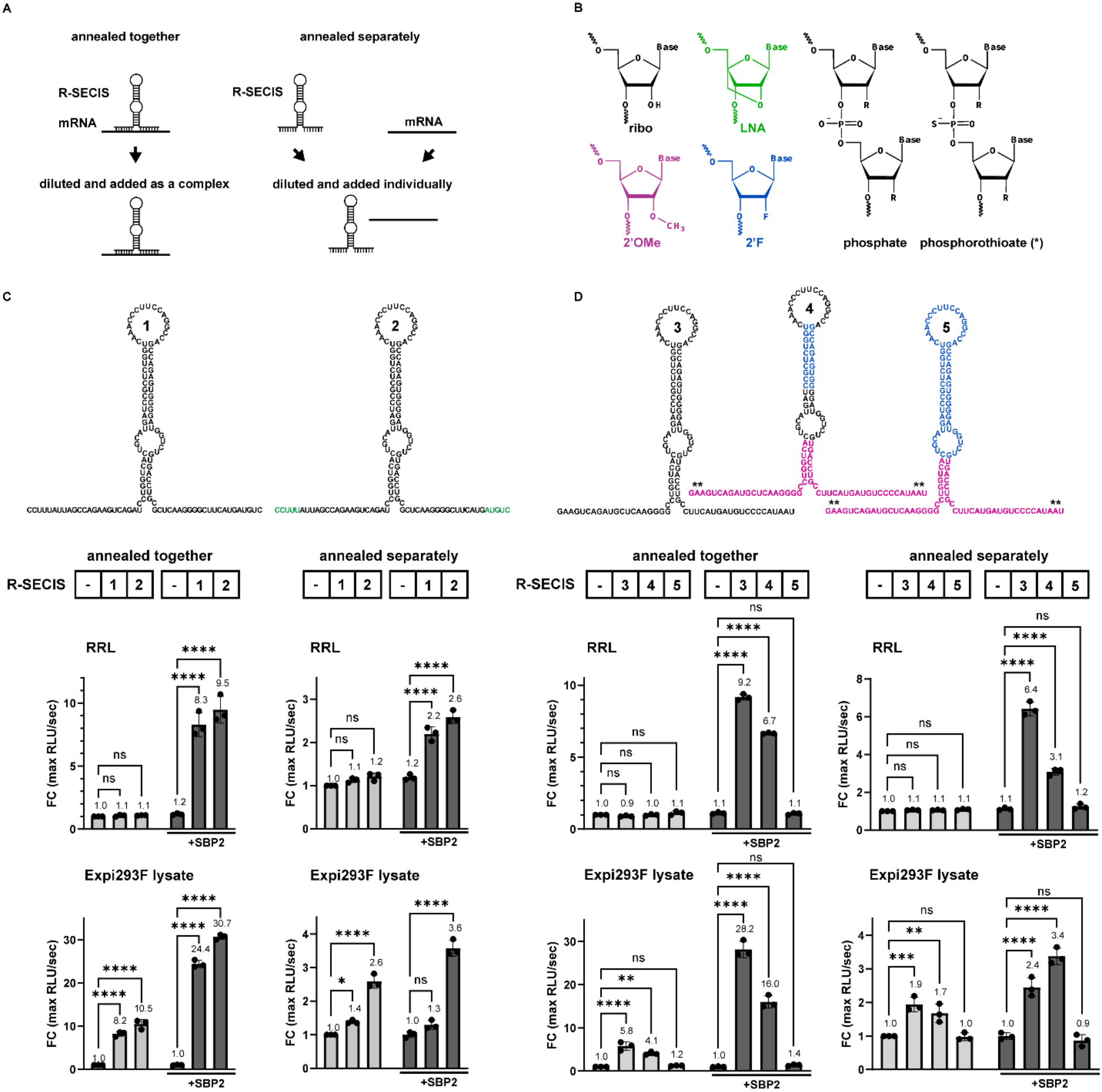
Nucleotide modifications affect R-SECIS activity. (**A**) Schematic of the two experimental approaches to study the effects of R-SECIS modifications. The PTC-reporter mRNA (Figure 2A) was capped and poly(A)-tailed, annealed to R-SECIS, and the mixture was diluted 100-fold upon addition to lysates. In the second approach, each component was added to lysates individually to the same final dilution. (**B**) Modifications used in R-SECIS. LNA, 2′ locked-nucleic acid; 2′ OMe, 2′-O-methyl; 2′ F, 2′-fluoro. (**C**) Upper. Schematics showing the unmodified R-SECIS (molecule 1) and LNA-modified R-SECIS (molecule 2; green nucleotides in legs). Lower. Bar graphs showing relative translation rates of the PTC-reporter pre-annealed to R-SECIS 1 or 2 (left graphs) or each component added individually (right graphs) in RRL or Expi293F lysates in the presence or absence of recombinant SBP2. (**D**) Upper. Schematics showing unmodified R-SECIS (molecule 3), partially modified R-SECIS (molecule 4), and fully modified R-SECIS (molecule 5). Modifications include 2′ OMe (magenta), 2′ F (blue), and phosphorothioate (marked by asterisks). Lower. Bar graphs showing relative translation rates of the PTC-reporter pre-annealed to R-SECIS 3-5 (left graphs) or each component added individually (right graphs), in RRL or Expi293F lysates in the presence or absence of recombinant SBP2. The R-SECIS used in C and D target different but overlapping regions of the reporter 3′ UTR. FC - Fold Change relative to the mRNA reporter control without R-SECIS. Data are presented as the mean and SD from 3 independent experiments. Statistical analysis was performed using a two-way ANOVA followed by Tukey’s multiple comparisons correction. P > 0.05 (ns), P ≤ 0.05 (*), P ≤ 0.01 (**), P ≤ 0.001 (***), P ≤ 0.0001 (****).

We tested three layers of R-SECIS modifications: (i) a minimally modified R-SECIS, in which only the legs were partially modified with locked nucleic acids (LNA) to increase target affinity, selectivity, and nuclease resistance (54); (ii) a nearly fully modified R-SECIS, in which the legs and helix 1 were modified by 2′-O-methyl and phosphorothioate modifications to increase nuclease resistance (46), and helix 2 was modified by the less bulky 2′-F (46); and (iii) a fully modified R-SECIS, in which the AUGA bulge and AAR loop were also converted into 2′-F nucleotides (Fig. 5).

When pre-annealed to mRNA, LNA-modified and unmodified R-SECIS constructs induced comparable readthrough efficiencies in both RRL and Expi293F lysates (Figure 5C). The R-SECIS constructs were partially active in Expi293F lysate without recombinant SBP2, indicating the presence of endogenous SPB2 (Figure 5C) (Supplementary Figure 1A, D). When added separately from mRNA, LNA-modified and unmodified R-SECIS constructs induced markedly lower readthrough efficiencies in both RRL and Expi293F lysates. Notably, whereas modified and unmodified R-SECIS performed similarly in RRL, the LNA-modified R-SECIS was >2-fold more active than unmodified R-SECIS in Expi293F lysate (Figure 5C). These results are consistent with LNA modifications conferring nuclease resistance and increasing target affinity (55).

When pre-annealed to mRNA, the nearly fully modified R-SECIS was ∼30-40% less active than non-modified R-SECIS in both RRL and Expi293F lysates (Figure 5D). When added separately from mRNA, however, the nearly fully modified R-SECIS was ∼50% less active than non-modified R-SEICS in RRL, but ∼30% more active in Expi293F lysate (Figure 5D). By contrast, the fully modified R-SECIS was completely inactive, in keeping with the importance of 2′-OH groups in the AAR motif, which forms A-minor interactions with 18S rRNA (14), and the potential sensitivity of the AUGA kink-turn fold to 2′ alterations (56).

Together, our findings demonstrate that modifications of R-SECIS can improve readthrough in the Expi293F cell-like environments, paving the way for developing highly stable and efficient R-SECIS.

### R-SECIS promotes readthrough in cells

To evaluate R-SECIS-induced readthrough in cells, we expressed short R-SECIS RNAs from a U6 promoter and a nanoluciferase N158X reporter mRNA flanked by rabbit beta-globin UTRs from the PGK promoter (see Methods). The constructs were transfected into HEK 293T cells cultured for 24 hours in the presence or absence of sodium selenite. Similarly to the results observed in RRL (Figure 1E), constructs expressing SelX R-SECIS with mRNA complementary legs induced ∼35-fold readthrough of the reporter mRNA over background, whereas constructs expressing R-SECIS with non-complementary legs did not (Figure 6A). The legless R-SECIS had a low readthrough activity (Figure 6A), in agreement with earlier data (8). Importantly, the AUCC mutants of R-SECIS were inactive (Figure 6A), in keeping with the requirement for SBP2 binding to the AUGA bulge. Moreover, consistent with the selenium-induced enhancement of *cis* SECIS function (57), R-SECIS-induced readthrough increased to ∼170-fold in the presence of sodium selenite (Figure 6A). Thus R-SECIS induces highly efficient and sequence-specific readthrough, dependent on the endogenous selenocysteine incorporation machinery.

**Figure 6.**
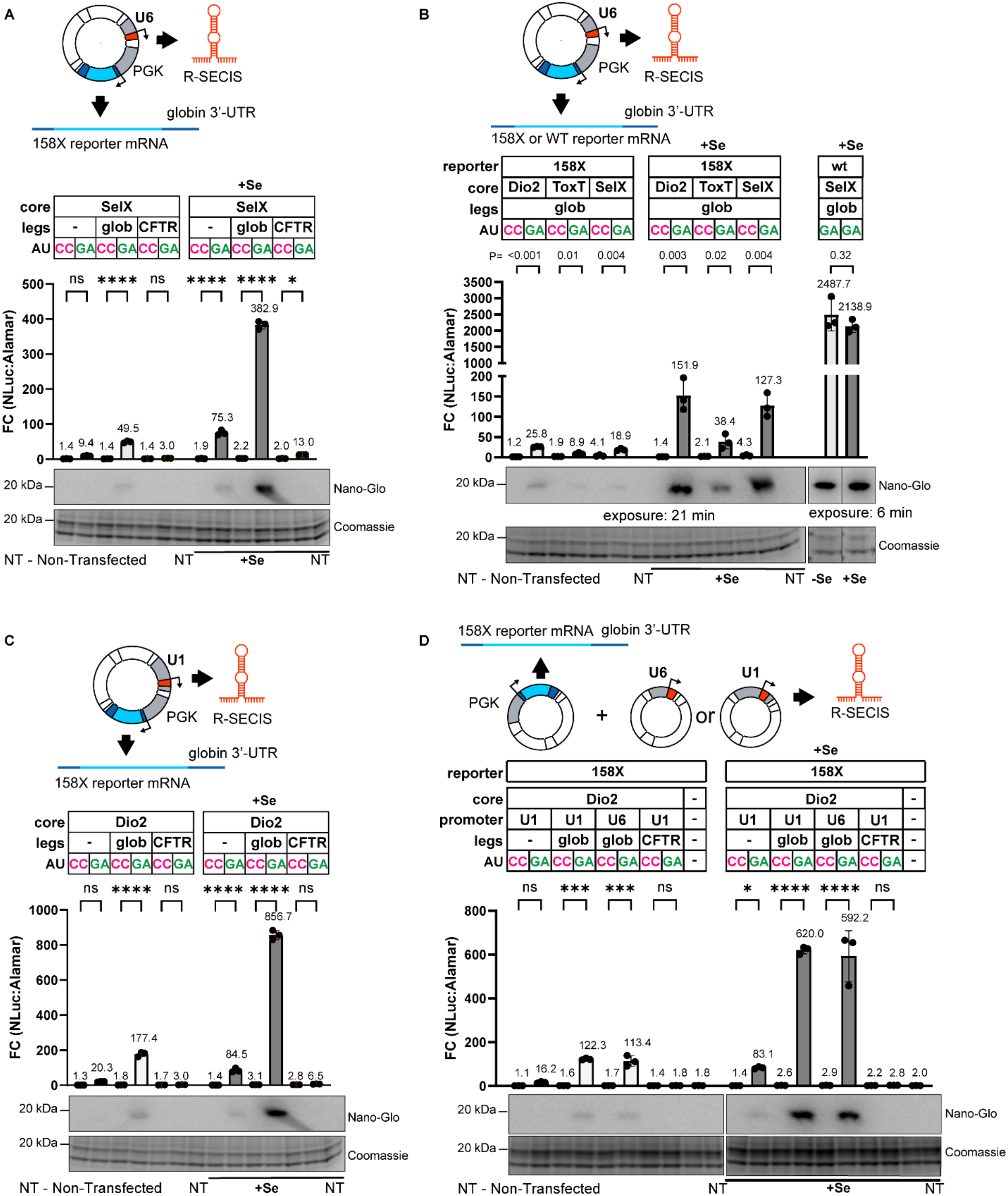
R-SECIS promotes readthrough in HEK 293T cells. (**A**) Schematics of the construct expressing R-SECIS (under a U6 promoter) and reporter N158X nanoluciferase with the beta-globin 3′ UTR (under a PGK promoter). The table shows the variants of the construct expressing R-SECIS with complementary (glob) or non-complementary (CFTR or no legs, -) legs, and with (pink) or without (green) the inactivating AUGA-to-AUCC mutation. Equal amounts of the constructs were used to transfect HEK293T cells, followed by 24 h incubation in the presence or absence of 100 nM sodium selenite. (**A-D**) Relative translation rates in cells after incubation, normalized for cell numbers using the AlamarBlue assay. In-gel luminescence analysis of the samples shows full-length nanoluciferase protein (uncropped gels are shown in Supplementary Figure 2). (**B**) Schematics of the construct expressing R-SECIS (under a U6 promoter) and reporter N158X or wild-type nanoluciferase with the beta-globin 3′ UTR (under a PGK promoter). The table shows the variants of the construct expressing R-SECIS with the complementary legs (glob) and different SECIS hairpins (Dio2, ToxoT, SelX), with or without the inactivating AUGA-to-AUCC mutation. Equal amounts of the constructs were used to transfect HEK293T cells, followed by 24 h incubation in the presence or absence of 100 nM sodium selenite. (**C**) Schematics of the construct expressing R-SECIS (under a U1 promoter) and reporter N158X nanoluciferase with the beta-globin 3′ UTR (under a PGK promoter). The table shows the variants of the construct expressing R-SECIS with complementary (glob) or non-complementary (CFTR or no legs, -) legs, and with or without the inactivating AUGA-to-AUCC mutation. Equal amounts of the constructs were used to transfect HEK293T cells, followed by 24 h incubation in the presence or absence of 100 nM sodium selenite. (**D**) Schematics of the construct expressing R-SECIS (under U6 or U1 promoters) and of the construct expressing reporter N158X nanoluciferase with the beta-globin 3′ UTR (under a PGK promoter). The table shows the variants of the construct expressing R-SECIS, as in upper panels. Equal amounts of R-SECIS constructs or a negative control (without an expression cassette) were co-transfected into HEK293T cells with equal amounts of the N158X reporter construct, followed by 24 h incubation in the presence or absence of 100 nM sodium selenite. FC - Fold Change relative to the lowest signal among the measured background signals. Data are presented as the mean and SD from 3 independent experiments. Statistical analysis was performed using a two-way ANOVA followed by Tukey’s multiple comparisons correction (**A, C, D**), P > 0.05 (ns), P ≤ 0.05 (*), P ≤ 0.01 (**), P ≤ 0.001 (***), P ≤ 0.0001 (****), or two-tailed unpaired t-tests with P=0.05 significance threshold (**B**).

Comparing R-SECIS constructs derived from SelX, Dio2, and ToxoT (58) revealed that Dio2 was modestly superior to SelX (Figure 6B). With selenium supplementation, the Dio2 R-SECIS readthrough yielded ∼6% of the signal observed from a wild-type reporter without PTC (Figure 6B). This level of protein restoration can be therapeutic for some diseases (59). Importantly, complementary and active R-SECIS did not alter the expression of the wild-type reporter (Figure 6B), emphasizing the specificity of R-SECIS toward premature stop codons.

The type of promoter used for the expression of a small RNA can affect the intracellular distribution of RNA resulting in different experimental outcomes (60). In addition to the U6 promoter, optimized for localizing transcripts to the nucleus, we tested U1-driven R-SECIS expression (Figure 6C), which is expected to guide R-SECIS into cytoplasm (60). The readthrough efficiency from U6 and U1 constructs was similar (Figure 6D), suggesting that R-SECIS might bind its target mRNA in the nucleus. Lastly, independent expression of the N158X reporter and the Dio2 R-SECIS supported robust readthrough, ∼240-fold higher than the negative AUGA->AUCC mutant control (Figure 6D). Together, these data demonstrate that R-SECIS can induce mRNA-specific and therapeutically relevant readthrough in human-derived cells.

## Discussion

In this study, we report a new approach to treat premature stop codon diseases via the endogenous selenocysteine incorporation machinery, in which trans-acting SECIS elements bind a target disease mRNA (R-SECIS) to induce readthrough. We show that R-SECIS works in cell-free lysates and in cells, in a sequence-specific manner (Figures 2, 6). A nearly fully modified R-SECIS retains high readthrough activity (Figures 4, 5), paving the way for designing modified R-SECIS for drug delivery. Alternatively, R-SECIS can be delivered via expression vector, resulting in high readthrough activity in cells (Figure 6).

Readthrough products of disease-causing stop codons often result in properly folded functional proteins even if a non-authentic amino acid is incorporated (61). We speculate that R-SECIS-induced selenocysteine incorporation should in most cases be beneficial. For example, firefly luciferase retains its activity upon Cys to Sec substitution (32), and our results show that nanoluciferase Asn158Sec is active too (Figure 3). An analysis of available structures of Sec-containing proteins reveals that Sec can be accommodated in main secondary structure motifs (Supplementary Figure 4B). Nevertheless, protein-specific effects of R-SECIS will need to be individually evaluated in future work for specific disease-causing mutations. To attenuate the possible effects of Sec incorporation on protein folding, protein stabilizers can be explored, such as CFTR correctors and potentiators (62). Furthermore, like *cis* SECIS (13, 57), the R-SECIS-induced readthrough efficiency depends on availability of the endogenous Sec machinery factors, such as SBP2 and selenium (Figures 2, 6; Supplementary Figure 1). SBP2 is ubiquitously expressed in human tissues (63) (https://www.proteinatlas.org/search/SECISBP2), and selenium is available as a supplement (64), but the efficiency and dependence of R-SECIS on selenium supplementation in disease-relevant tissues remain to be investigated.

R-SECIS represents a unique approach to target several mutations in an mRNA-specific manner. The ability of R-SECIS to elicit readthrough at a long distance from its binding site in the target 3′ UTR makes it possible to use one construct, optimized for delivery and binding, for the treatment of different disease-causing premature stop codons in an mRNA (Figure 7), as exemplified by the N158X and proximity reporters here (Figure 4). In summary, our findings reveal R-SECIS as a promising approach to nonsense readthrough, whose therapeutic potential needs to be further assessed in future studies.

**Figure 7.**
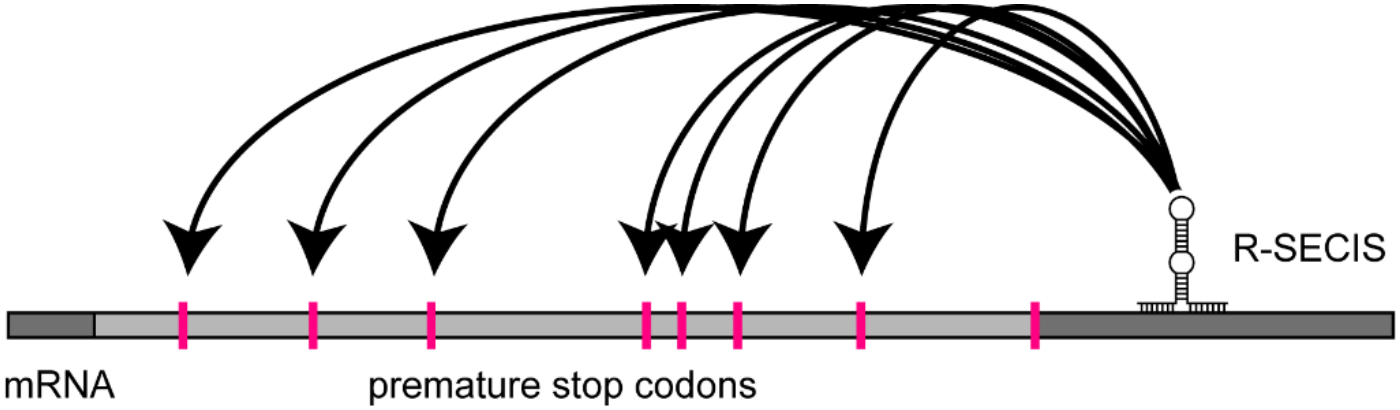
One R-SECIS may allow treatment of many premature termination alleles.

## Acknowledgments

We thank Dr. Ivan Sorokin for the development of and advice on HEK293T lysate preparation; Dr. Ebru Kaymak and Emily Sholi for help with preparing translation-ready lysates. We thank Dr. Darryl Conte Jr. for helpful comments on the manuscript. D.S. is deeply grateful to his high school biology teacher, Natalia V. Indrikova, whose guidance and encouragement helped shape his path toward becoming a scientist.

Authors contribution

D.S. conceived and designed the project, performed experiments, and prepared figures; I.L. performed cell culture experiments, and prepared lysates; A.A.K. conceived and designed the project, and secured funding. All authors contributed to data analysis, manuscript writing and editing.

## Funding

This work was supported by Emily’s Entourage, CFF grant (KOROST25G0) and NIH grant (R35GM127094) to A.A.K.

## Competing interests

D.S. and A.A.K. are named co-inventors of a provisional patent filing (pending) related to the findings described in this study.

## References

1. Mort, M., Ivanov, D., Cooper, D.N. and Chuzhanova, N.A. (2008) A meta-analysis of nonsense mutations causing human genetic disease. Hum. Mutat., 29, 1037–1047.

2. Porter, J.J., Heil, C.S. and Lueck, J.D. (2021) Therapeutic promise of engineered nonsense suppressor tRNAs. Wiley Interdiscip. Rev. RNA, 10.1002/wrna.1641.

3. Wangen, J.R. and Green, R. (2020) Stop codon context influences genome-wide stimulation of termination codon readthrough by aminoglycosides. Elife, 9.

4. Gurzeler, L.A., Link, M., Ibig, Y., Schmidt, I., Galuba, O., Schoenbett, J., Gasser-Didierlaurant, C., Parker, C.N., Mao, X., Bitsch, F., et al. (2023) Drug-induced eRF1 degradation promotes readthrough and reveals a new branch of ribosome quality control. Cell Rep., 42.

5. 5. Baradaran-Heravi, A., Balgi, A.D., Hosseini-Farahabadi, S., Choi, K., Has, C. and Roberge, M. (2021) Effect of small molecule eRF3 degraders on premature termination codon readthrough. Nucleic Acids Res., 10.1093/nar/gkab194.

6. Jiang, M., Karasawa, T. and Steyger, P.S. (2017) Aminoglycoside-induced cochleotoxicity: A review. Front. Cell. Neurosci., 10.3389/fncel.2017.00308.

7. Susorov, D., Echeverria, D., Khvorova, A. and Korostelev, A.A. (2024) mRNA-specific readthrough of nonsense codons by antisense oligonucleotides (R-ASOs). Nucleic Acids Res., 52, 8687–8701.

8. Berry, M.J., Banu, L., Harney, J.W. and Larsen, P.R. (1993) Functional characterization of the eukaryotic SECIS elements which direct selenocysteine insertion at UGA codons. EMBO J., 12, 3315–3322.

9. Labunskyy, V.M., Hatfield, D.L. and Gladyshev, V.N. (2014) Selenoproteins: Molecular pathways and physiological roles. Physiol. Rev., 94, 739–777.

10. Latrèche, L., Jean-Jean, O., Driscoll, D.M. and Chavatte, L. (2009) Novel structural determinants in human SECIS elements modulate the translational recoding of UGA as selenocysteine. Nucleic Acids Res., 37, 5868–5880.

11. Fagegaltier, D., Hubert, N., Yamada, K., Mizutani, T., Carbon, P. and Krol, A. (2000) Characterization of mSelB, a novel mammalian elongation factor for selenoprotein translation. EMBO J., 10.1093/emboj/19.17.4796.

12. Tujebajeva, R.M., Copeland, P.R., Xu, X.M., Carlson, B.A., Harney, J.W., Driscoll, D.M., Hatfield, D.L. and Berry, M.J. (2000) Decoding apparatus for eukaryotic selenocysteine insertion. EMBO Rep., 10.1093/embo-reports/kvd033.

13. Copeland, P.R., Fletcher, J.E., Carlson, B.A., Hatfield, D.L. and Driscoll, D.M. (2000) A novel RNA binding protein, SBP2, is required for the translation of mammalian selenoprotein mRNAs. EMBO J., 10.1093/emboj/19.2.306.

14. Hilal, T., Killam, B.Y., Grozdanović, M., Dobosz-Bartoszek, M., Loerke, J., Bürger, J., Mielke, T., Copeland, P.R., Simonović, M. and Spahn, C.M.T. (2022) Structure of the mammalian ribosome as it decodes the selenocysteine UGA codon. Science (80-.)., 376.

15. 15. Romagné, F., Santesmasses, D., White, L., Sarangi, G.K., Mariotti, M., Hübler, R., Weihmann, A., Parra, G., Gladyshev, V.N., Guigó, R., et al. (2014) SelenoDB 2.0: Annotation of selenoprotein genes in animals and their genetic diversity in humans. Nucleic Acids Res., 10.1093/nar/gkt1045.

16. Mariotti, M., Lobanov, A. V., Guigo, R. and Gladyshev, V.N. (2013) SECISearch3 and Seblastian: New tools for prediction of SECIS elements and selenoproteins. Nucleic Acids Res., 10.1093/nar/gkt550.

17. Grabundzija, I., Irgang, M., Mátés, L., Belay, E., Matrai, J., Gogol-Döring, A., Kawakami, K., Chen, W., Ruiz, P., Chuah, M.K.L., et al. (2010) Comparative analysis of transposable element vector systems in human cells. Mol. Ther., 10.1038/mt.2010.47.

18. Aleksashin, N.A., Chang, S.T.L. and Cate, J.H.D. (2023) A highly efficient human cell-free translation system. RNA, 10.1261/RNA.079825.123.

19. Sorokin, I. (2023) Some structural and functional aspects of eukaryotic translation machinery in active and inhibited states. 10.33612/DISS.829745603.

20. Faussner, A., Deininger, M.M., Weber, C. and Steffens, S. (2022) Direct addition of poly-lysine or polyethylenimine to the medium: A simple alternative to plate pre-coating. PLoS One, 10.1371/journal.pone.0260173.

21. Li, H., Wu, C., Du, M., Chen, Y., Hou, X., Yang, Y. and Xie, K. (2021) A versatile nanoluciferase toolkit and optimized in-gel detection method for protein analysis in plants. Mol. Breed., 10.1007/s11032-021-01210-7.

22. Seibel, P.N., Müller, T., Dandekar, T. and Wolf, M. (2008) Synchronous visual analysis and editing of RNA sequence and secondary structure alignments using 4SALE. BMC Res. Notes, 10.1186/1756-0500-1-91.

23. Waterhouse, A.M., Procter, J.B., Martin, D.M.A., Clamp, M. and Barton, G.J. (2009) Jalview Version 2-A multiple sequence alignment editor and analysis workbench. Bioinformatics, 25, 1189–1191.

24. Ranwez, V., Douzery, E.J.P., Cambon, C., Chantret, N. and Delsuc, F. (2018) MACSE v2: Toolkit for the alignment of coding sequences accounting for frameshifts and stop codons. Mol. Biol. Evol., 10.1093/molbev/msy159.

25. Meng, E.C., Goddard, T.D., Pettersen, E.F., Couch, G.S., Pearson, Z.J., Morris, J.H. and Ferrin, T.E. (2023) UCSF ChimeraX: Tools for structure building and analysis. Protein Sci., 32.

26. Jumper, J., Evans, R., Pritzel, A., Green, T., Figurnov, M., Ronneberger, O., Tunyasuvunakool, K., Bates, R., Žídek, A., Potapenko, A., et al. (2021) Highly accurate protein structure prediction with AlphaFold. Nature, 596, 583–589.

27. Bertoni, D., Tsenkov, M., Magana, P., Nair, S., Pidruchna, I., Querino Lima Afonso, M., Midlik, A., Paramval, U., Lawal, D., Tanweer, A., et al. (2026) AlphaFold Protein Structure Database 2025: a redesigned interface and updated structural coverage. Nucleic Acids Res., 10.1093/nar/gkaf1226.

28. Croll, T.I. (2018) ISOLDE: A physically realistic environment for model building into low-resolution electron-density maps. Acta Crystallogr. Sect. D Struct. Biol., 74, 519–530.

29. Berman, H.M., Westbrook, J., Feng, Z., Gilliland, G., Bhat, T.N., Weissig, H., Shindyalov, I.N. and Bourne, P.E. (2000) The Protein Data Bank. Nucleic Acids Res., 10.1093/nar/28.1.235.

30. Lovell, S.C., Davis, I.W., Iii, W.B.A., de Bakker, P.I.W., Word, J.M., Prisant, M.G., Richardson, J.S. and Richardson, D.C. (2003) Structure validation by Calpha geometry: Phi,psi and Cbeta deviation. Proteins.

31. Kerpedjiev, P., Hammer, S. and Hofacker, I.L. (2015) Forna (force-directed RNA): Simple and effective online RNA secondary structure diagrams. Bioinformatics, 10.1093/bioinformatics/btv372.

32. Mehta, A., Rebsch, C.M., Kinzyi, S.A., Fletcher, J.E. and Copeland, P.R. (2004) Efficiency of mammalian selenocysteine incorporation. J. Biol. Chem., 279, 37852–37859.

33. Martin, G.W., Harney, J.W. and Berry, M.J. (1996) Selenocysteine incorporation in eukaryotes: Insights into mechanism and efficiency from sequence, structure, and spacing proximity studies of the type 1 deiodinase SECIS element. Rna, 2, 171– 182.

34. Brown, C.M., Stockwell, P.A., Trotman, C.N.A. and Tate, W.P. (1990) Sequence analysis suggests that tetra-nucleotides signal the termination of protein synthesis in eukaryotes. Nucleic Acids Res., 18, 6339–6345.

35. Trotta, E. (2016) Selective forces and mutational biases drive stop codon usage in the human genome: A comparison with sense codon usage. BMC Genomics, 10.1186/s12864-016-2692-4.

36. 36. Shetty, S.P., Sturts, R., Vetick, M. and Copeland, P.R. (2018) Processive incorporation of multiple selenocysteine residues is driven by a novel feature of the selenocysteine insertion sequence. J. Biol. Chem., 10.1074/jbc.RA118.005211.

37. Huber, R.E. and Criddle, R.S. (1967) Comparison of the chemical properties of selenocysteine and selenocystine with their sulfur analogs. Arch. Biochem. Biophys., 10.1016/0003-9861(67)90136-1.

38. Bak, D.W. and Weerapana, E. (2022) Chemoproteomic interrogation of selenocysteine by low-pH isoTOP-ABPP. In Methods in Enzymology.

39. Machleidt, T., Woodroofe, C.C., Schwinn, M.K., Méndez, J., Robers, M.B., Zimmerman, K., Otto, P., Daniels, D.L., Kirkland, T.A. and Wood, K. V. (2015) NanoBRET-A Novel BRET Platform for the Analysis of Protein-Protein Interactions. ACS Chem. Biol., 10.1021/acschembio.5b00143.

40. Dixon, A.S., Schwinn, M.K., Hall, M.P., Zimmerman, K., Otto, P., Lubben, T.H., Butler, B.L., Binkowski, B.F., MacHleidt, T., Kirkland, T.A., et al. (2016) NanoLuc Complementation Reporter Optimized for Accurate Measurement of Protein Interactions in Cells. ACS Chem. Biol., 11, 400–408.

41. Susorov, D., Egri, S. and Korostelev, A.A. (2020) Termi-Luc: A versatile assay to monitor full-protein release from ribosomes. Rna, 26, 2044–2050.

42. Takyar, S., Hickerson, R.P. and Noller, H.F. (2005) mRNA helicase activity of the ribosome. Cell, 120, 49–58.

43. Walczak, R., Westhof, E., Carbon, P. and Krol, A. (1996) A novel RNA structural motif in the selenocysteine insertion element of eukaryotic selenoprotein mRNAs. RNA.

44. Chen, Y.G. and Hur, S. (2022) Cellular origins of dsRNA, their recognition and consequences. Nat. Rev. Mol. Cell Biol., 10.1038/s41580-021-00430-1.

45. Kim, H., Lee, Y.Y. and Kim, V.N. (2025) The biogenesis and regulation of animal microRNAs. Nat. Rev. Mol. Cell Biol., 10.1038/s41580-024-00805-0.

46. Egli, M. and Manoharan, M. (2023) Chemistry, structure and function of approved oligonucleotide therapeutics. Nucleic Acids Res., 10.1093/nar/gkad067.

47. Pelham, H.R.B. and Jackson, R.J. (1976) An Efficient mRNA-Dependent Translation System from Reticulocyte Lysates. Eur. J. Biochem., 67, 247–256.

48. Rifo, R.S., Ricci, E.P., Décimo, D., Moncorgé, O. and Ohlmann, T. (2007) Back to basics: The untreated rabbit reticulocyte lysate as a competitive system to recapitulate cap/poly(A) synergy and the selective advantage of IRES-driven translation. Nucleic Acids Res., 35.

49. 49. Svitkin, V.Y., Ovchinnikov, P.L., Dreyfuss, G. and Sonenberg, N. (1996) General RNA binding proteins render translation cap dependent. EMBO J., 15, 7147–7155.

50. Wakiyama, M., Futami, T. and Miura, K. (1997) Poly(A) dependent translation in rabbit reticulocyte lysate. Biochimie, 10.1016/S0300-9084(97)86937-4.

51. Urdaneta, E.C., Vieira-Vieira, C.H., Hick, T., Wessels, H.H., Figini, D., Moschall, R., Medenbach, J., Ohler, U., Granneman, S., Selbach, M., et al. (2019) Purification of cross-linked RNA-protein complexes by phenol-toluol extraction. Nat. Commun., 10.1038/s41467-019-08942-3.

52. Ziegelmüller, J., Kouvelas, N., Schwaller, N., Thambythurai, P., Hofer, A.M., Mühlemann, O. and Karousis, E.D. (2025) Efficient cell-free translation from diverse human cell types. J. Biol. Chem., 10.1016/j.jbc.2025.110307.

53. Solodushko, V. and Fouty, B. (2023) Terminal hairpins improve protein expression in IRES-initiated mRNA in the absence of a cap and polyadenylated tail. Gene Ther., 10.1038/s41434-023-00391-4.

54. Grünweller, A. and Hartmann, R.K. (2007) Locked nucleic acid oligonucleotides: The next generation of antisense agents? BioDrugs, 21, 235–243.

55. You, Y., Moreira, B.G., Behlke, M.A. and Owczarzy, R. (2006) Design of LNA probes that improve mismatch discrimination. Nucleic Acids Res., 10.1093/nar/gkl175.

56. Liu, J. and Lilley, D.M.J. (2007) The role of specific 2′-hydroxyl groups in the stabilization of the folded conformation of kink-turn RNA. RNA, 10.1261/rna.285707.

57. Low, S.C., Grundner-Culemann, E., Harney, J.W. and Berry, M.J. (2000) SECIS-SBP2 interactions dictate selenocysteine incorporation efficiency and selenoprotein hierarchy. EMBO J., 10.1093/emboj/19.24.6882.

58. Novoselov, S. V., Lobanov, A. V., Hua, D., Kasaikina, M. V., Hatfield, D.L. and Gladyshev, V.N. (2007) A highly efficient form of the selenocysteine insertion sequence element in protozoan parasites and its use in mammalian cells. Proc. Natl. Acad. Sci. U. S. A., 10.1073/pnas.0610683104.

59. Keeling, K.M. and Bedwell, D.M. (2011) Suppression of nonsense mutations as a therapeutic approach to treat genetic diseases. Wiley Interdiscip. Rev. RNA, 10.1002/wrna.95.

60. Cheng, E.C.K., Lam, J.K.C. and Kwon, S.C. (2025) Cytosolic CRISPR RNAs for efficient application of RNA-targeting CRISPR-Cas systems. EMBO Rep., 10.1038/s44319-025-00399-4.

61. Xue, X., Mutyam, V., Thakerar, A., Mobley, J., Bridges, R.J., Rowe, S.M., Keeling, K.M. and Bedwell, D.M. (2017) Identification of the amino acids inserted during suppression of CFTR nonsense mutations and determination of their functional consequences. Hum. Mol. Genet., 10.1093/hmg/ddx196.

62. Mutyam, V., Sharma, J., Li, Y., Peng, N., Chen, J., Tang, L.P., Libby, E.F., Singh, A.K., Conrath, K. and Rowe, S.M. (2021) Novel correctors and potentiators enhance translational readthrough in CFTR nonsense mutations. Am. J. Respir. Cell Mol. Biol., 10.1165/rcmb.2019-0291OC.

63. Uhlén, M., Fagerberg, L., Hallström, B.M., Lindskog, C., Oksvold, P., Mardinoglu, A., Sivertsson, Å., Kampf, C., Sjöstedt, E., Asplund, A., et al. (2015) Tissue-based map of the human proteome. Science (80-.)., 10.1126/science.1260419.

64. Xia, Y., Hill, K.E., Li, P., Xu, J., Zhou, D., Motley, A.K., Wang, L., Byrne, D.W. and Burk, R.F. (2010) Optimization of selenoprotein P and other plasma selenium biomarkers for the assessment of the selenium nutritional requirement: A placebo-controlled, double-blind study of selenomethionine supplementation in selenium-deficient Chinese subjects. Am. J. Clin. Nutr., 10.3945/ajcn.2010.29642.

