## Supplementary Figures for "Stop-codon readthrough by the trans-acting selenocysteine incorporation system (R-SECIS)"

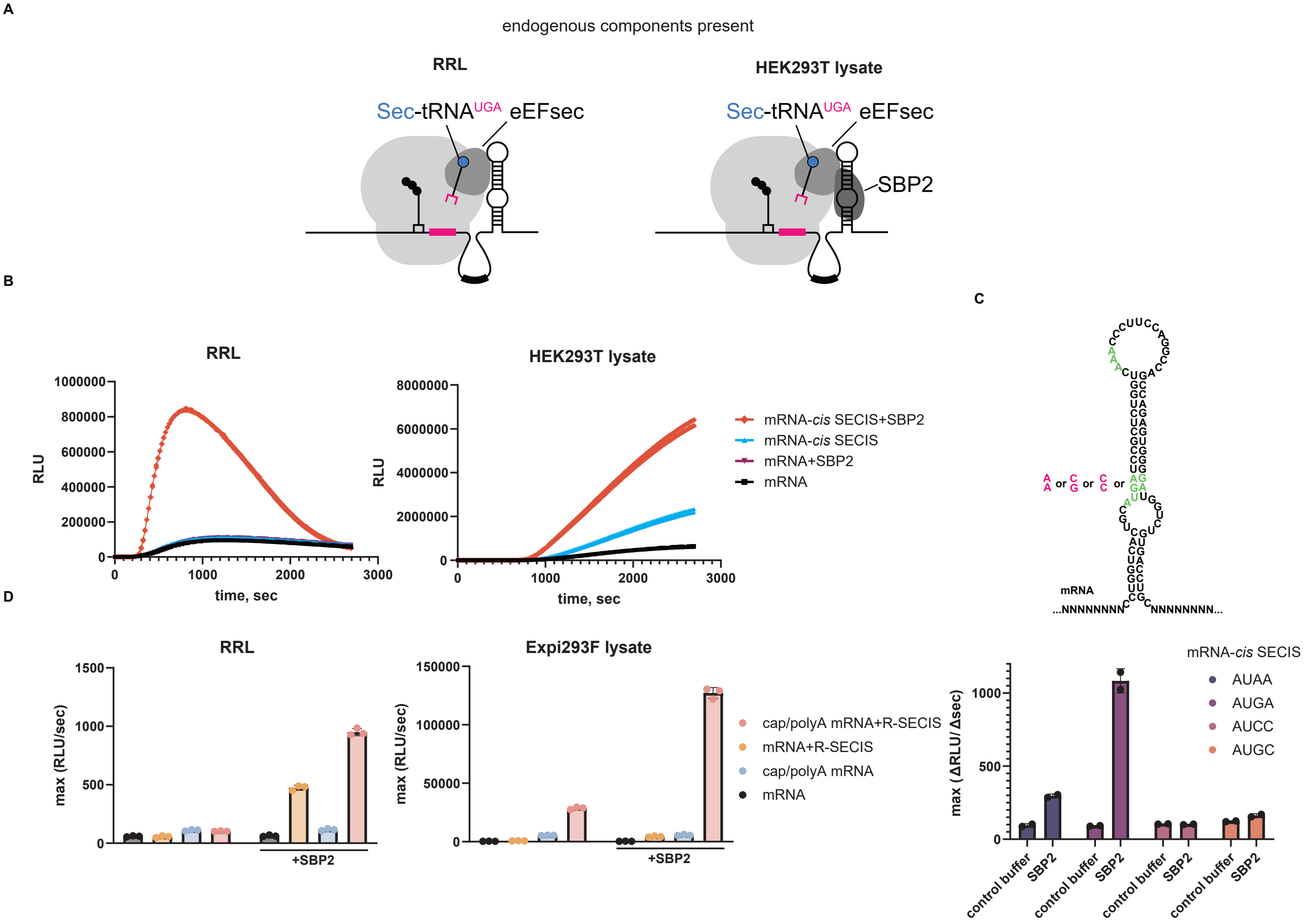


**Supplementary Figure 1**. UGA readthrough by the cis SelX SECIS in RRL and HEK293T lysates. **A**) Schematics of the components of selenocysteine machinery in RRL and HEK293T lysates. **B)** Time progress curves of translation (RLU) of the SECIS- and PTC- containing nanoluciferase reporter mRNAs and negative control in RRL and HEK 293T lysates in the presence or absence of recombinant SBP2; RRL requires supplementation with SBP2, whereas HEK 293T lysate has an endogenous SBP2 activity that is enhanced by the addition of recombinant SBP2. **C**) Schematic representation (upper panel) of mutations (magenta) in the conserved AUGA bulge (green) in the SECIS hairpin; lower panel shows maximum rates of translation (RLU/sec) of nanoluciferase mRNA reporters with wild-type or mutated cis-SECIS. **D**) Maximum rates of translation (RLU/sec) of nanoluciferase mRNA reporters with or without the cap and poly(A)-tail in RRL and Expi293F (HEK293-derived suspension cells) lysates, in the presence or absence of R-SECIS and recombinant SBP2. Data are presented as the mean and SD from two (C) or three independent experiments (D).

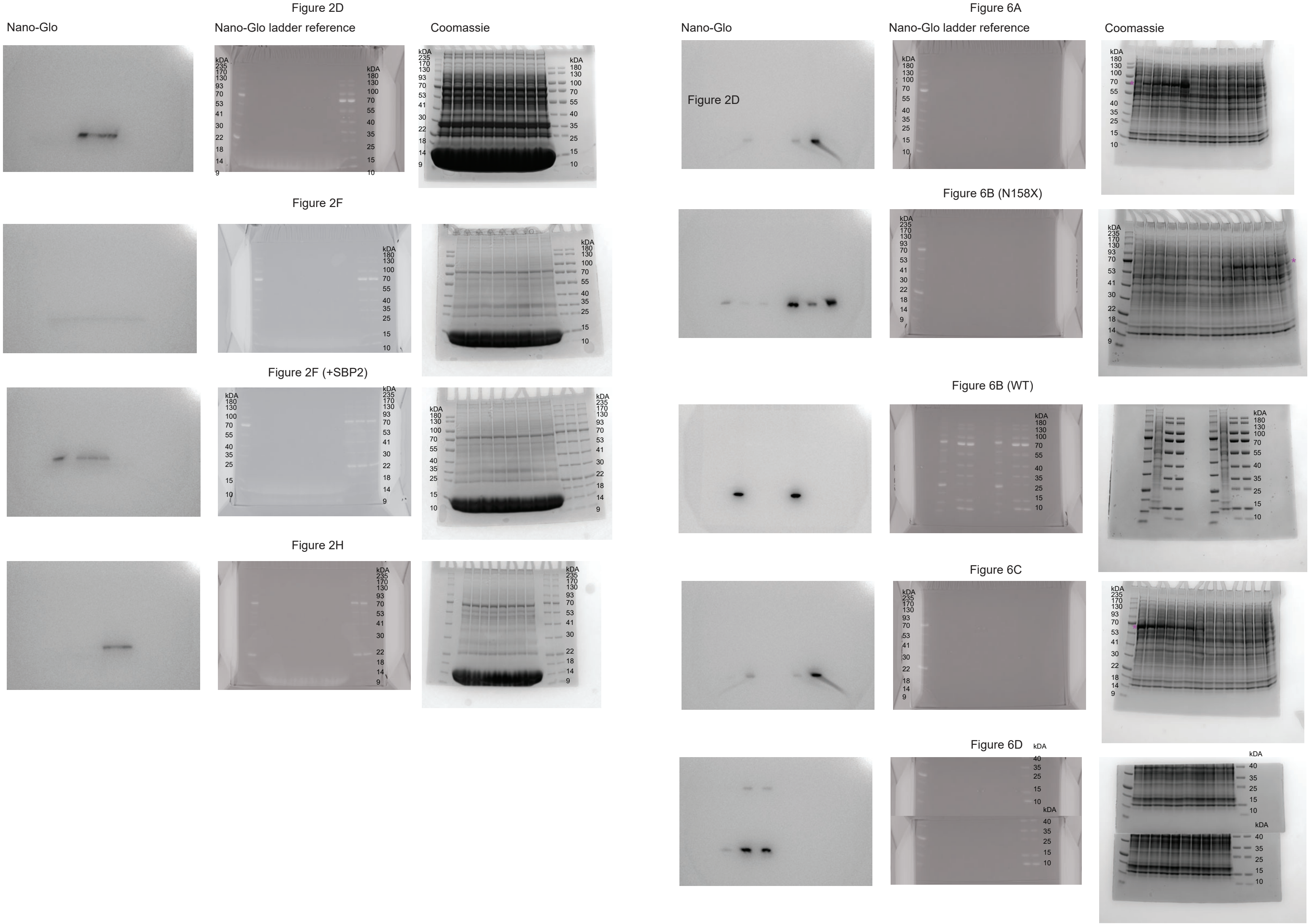



**Supplementary Figure 2**. Uncropped gels presented on Figures 2 and 6. The band labeled with magenta asterisk corresponds to BSA carried over from the cell growth media (confirmed by mass spectrometry).

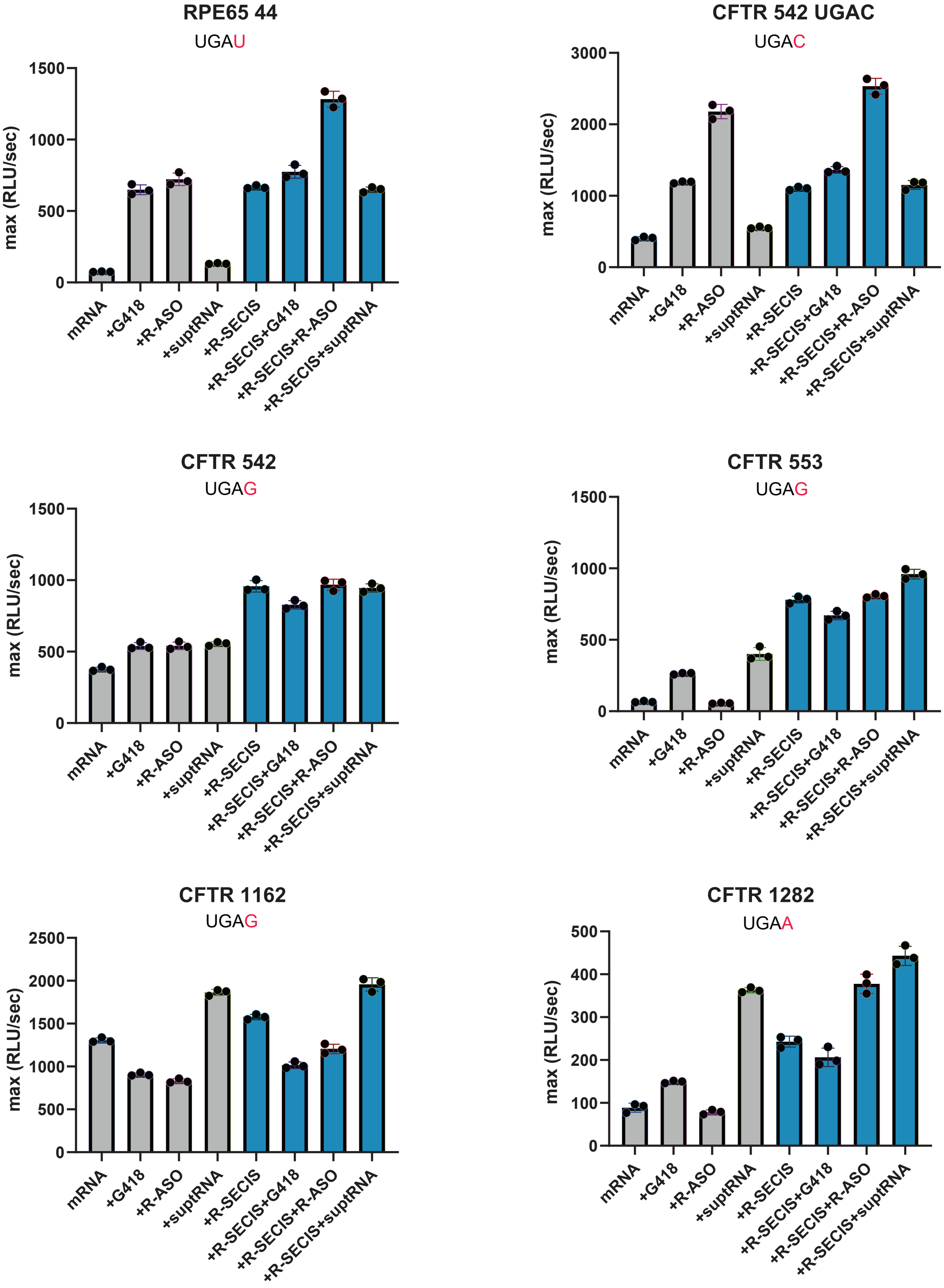



**Supplementary Figure 3**. Translation rates of nanoluciferase mRNA reporters with PTCs in different sequence contexts in the absence (mRNA only) or presence of R-SECIS, G418, suppressor tRNA, or R-ASO, as indicated. The premature stop context is indicated above each graph. Samples treated with R-SECIS are colored blue. Data are presented as a mean with SD (n=3).

**A**

| Protein | NCBI id | Min distance, nt | NCBI id | Max distance, nt |
| --- | --- | --- | --- | --- |
| TRX1 | XM_079335394.1 | 40 | XM_066082836.1 | 3465 |
| SelenoO | XM_004845336.3 | 55 | XM_022754250.1 | 593 |
| TRX2 | XM_077677127.1 | 58 | XM_073840626.1 | 4986 |
| SelenoK | XM_028454075.1 | 60 | XM_080854180.1 | 240 |
| TRX3 | XM_057706901.1 | 89 | XM_073851433.1 | 1158 |
| SelenoS | XM_077564850.1 | 102 | XM_061704338.1 | 2600 |

**B**

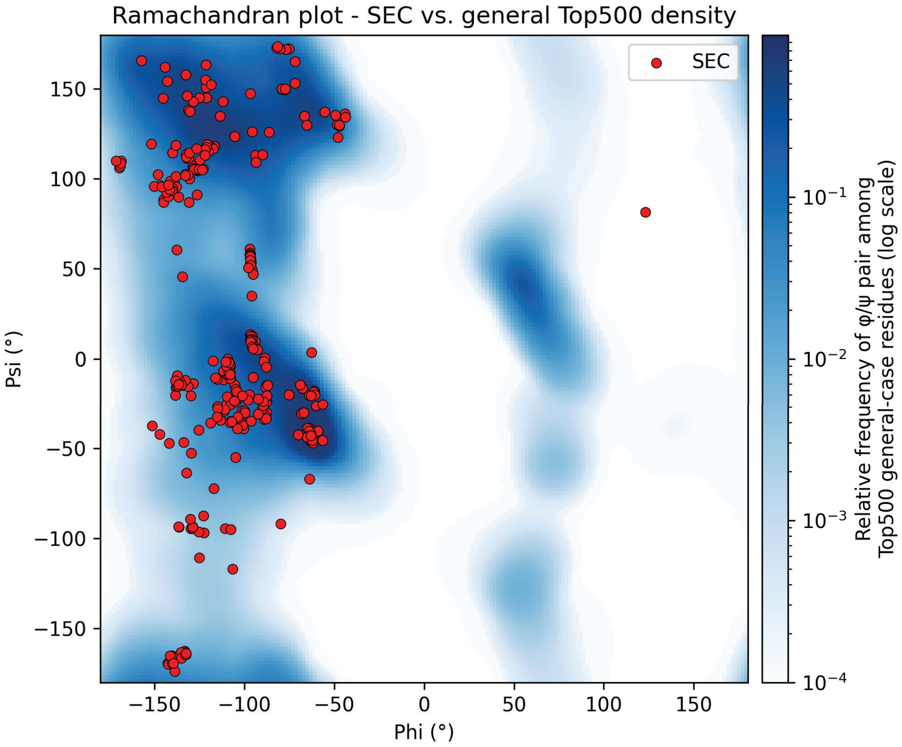



**Supplementary Figure 4**. Positions of SECIS and conformations of selenocysteine in endogenously encoded proteins. **A**) Minimal and maximal distances between cis-SECIS elements and premature UGAs located close to authentic stop codons in some selenoproteins. **B**) Ramachandran plot showing the backbone torsion angles for Sec residues (red) from the protein data bank (https://www.rcsb.org/) and common amino acids (blue) from the top 500 structures from the same database (1).


1. Lovell,S.C., Davis,I.W., Iii,W.B.A., de Bakker,P.I.W., Word,J.M., Prisant,M.G., Richardson,J.S. and Richardson,D.C. (2003) Structure validation by Calpha geometry: Phi,psi and Cbeta deviation. Proteins.

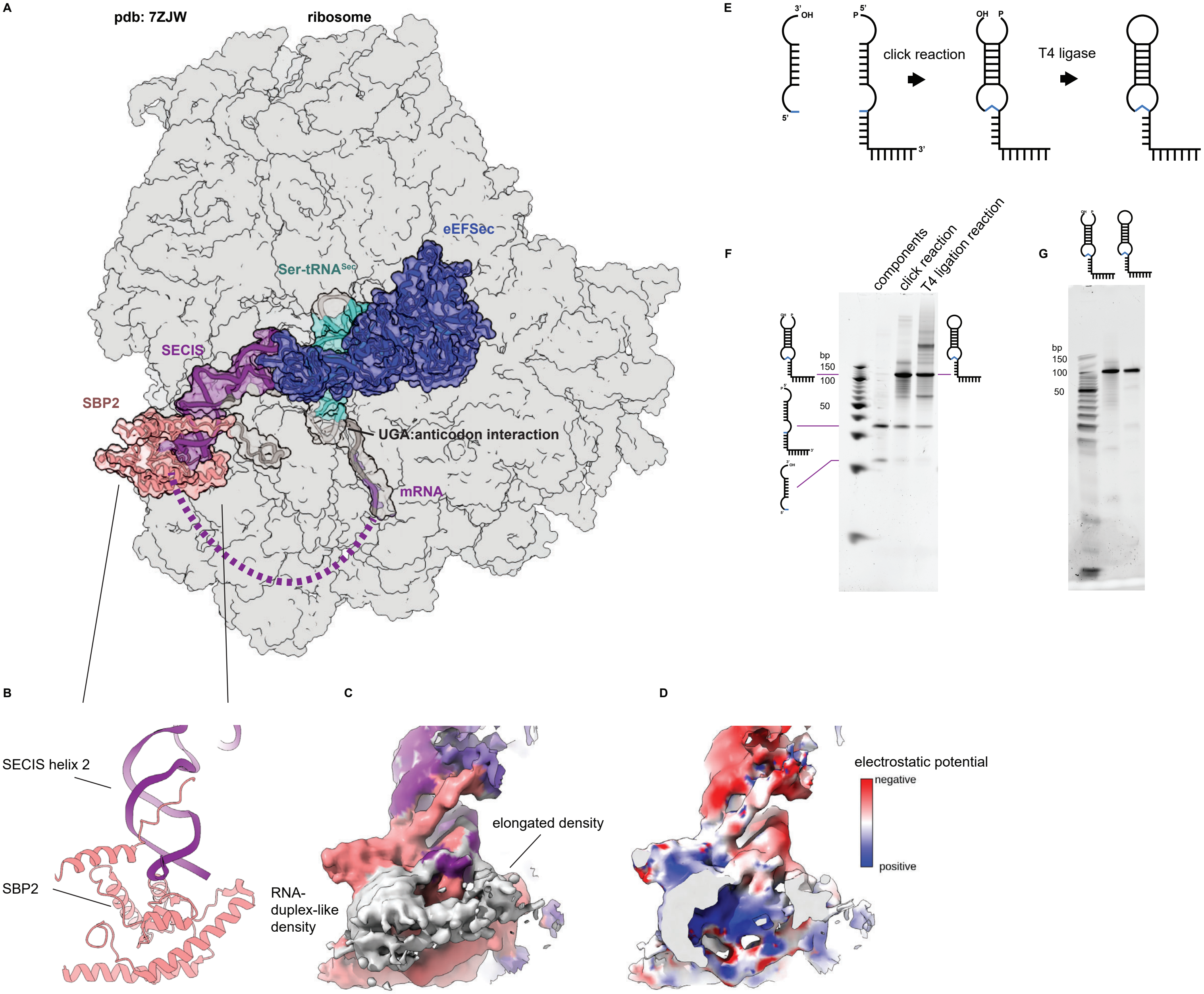


**Supplementary Figure 5**. (**A**) Cryo-EM structure of the human 80S “selenosome” complex (pdb: 7ZJW (2)); cartoons and solvent-excluded Van der Waals surfaces are shown. The dashed line represents the unmodeled linker between SECIS and the rest of mRNA. (**B**) Cartoon representation of the modeled parts of SECIS•SBP2 complex at the base of SECIS hairpin-loop. (**C**) Cryo-EM map of SBP2-bound SECIS contains unmodeled density (gray) putatively corresponding to helix 1 and AUGA bulge loop (emdb 14751 (2) smoothed in ChimeraX (3) with a Gaussian filter of sDev 1). The colored parts correspond to modeled atomic structures in (C). (**D**) Charge distribution around the unmodeled density (not shown), suggesting a binding site at SBP2 for negatively charged RNA. (E) Schematic of the preparation of R-SECIS with click-link. (F) Denaturing PAGE (8 M urea/15% polyacrylamide) analysis showing the intermediates from the scheme in panel (E). (G) Denaturing PAGE (8 M urea/15% polyacrylamide) analysis of the purified R-SECIS products used in reactions.


2. Hilal,T., Killam,B.Y., Grozdanović,M., Dobosz-Bartoszek,M., Loerke,J., Bürger,J., Mielke,T., Copeland,P.R., Simonović,M. and Spahn,C.M.T. (2022) Structure of the mammalian ribosome as it decodes the selenocysteine UGA codon. Science (80-. )., 376.

3. Meng,E.C., Goddard,T.D., Pettersen,E.F., Couch,G.S., Pearson,Z.J., Morris,J.H. and Ferrin,T.E. (2023) UCSF ChimeraX: Tools for structure building and analysis. Protein Sci., 32
